# Transcriptional remodeling tailors the DNA repair repertoire to the demands of B cell activation

**DOI:** 10.64898/2026.12.16.774146

**Authors:** Maria Berruezo-Llacuna, Adrià Gassó-Alern, Andranik Ivanov, Clara Paulina Penningh, Svenja Ebeling, Dieter Beule, Arnab Ray Chaudhuri, Julian Stingele, Michela Di Virgilio

## Abstract

The regulation of DNA repair has been extensively studied in response to DNA damage, yet how cells remodel their repair machinery to meet changing physiological demands remains largely unexplored. B cell activation poses a unique challenge: preserving genome integrity while enabling antibody diversification. By interrogating a comprehensive, mechanistically curated repertoire of mammalian DNA repair factors, we uncover distinct phases of preferential maintenance of gene expression and widespread induction across all repair pathways, alongside selective repression. This remodeling is conserved between mouse and human B cells, precedes substantial DNA replication and is not triggered by AID-induced DNA damage. We reveal the functional significance of this regulatory layer for antibody diversification during B cell responses by perturbing the expression of HMCES, one of the most persistently repressed DNA repair factors. Hence, transcriptional DNA repair remodeling is an integral component of the B cell activation program, extending beyond increased repair capacity to the selective regulation of repair activities according to the changing demands of humoral immunity.

## Introduction

The maintenance of genome integrity is a fundamental requirement for cellular function and survival.^1,2^ DNA damage can result from exposure to exogenous genotoxic agents, including ultraviolet radiation, ionizing radiation, and environmental chemicals.^3^ Endogenous threats to genome integrity arise continuously from the intrinsic chemical instability of DNA and cellular processes such as metabolism, transcription, and DNA replication.^3,4^ To counteract the diversity of these lesions, cells employ multiple DNA repair pathways with different substrate preferences and molecular mechanisms.^2^

Our understanding of the regulation of DNA repair has largely emerged from studies investigating how cells respond to DNA damage. These studies have uncovered mechanisms that control the recruitment, assembly, and activity of DNA repair factors through post-translational modifications, protein-protein interactions, and changes in chromatin organization.^1,5^ While the immediate repair response relies largely on the regulation of pre-existing proteins, changes in the abundance of DNA repair factors through transcriptional regulation provide an additional, less extensively characterized mechanism of adaptation to genotoxic stress.^6^ Damage-induced transcriptional regulation of DNA repair factors has been documented across multiple repair pathways, encompassing both the induction and repression of individual factors and the coordinated regulation of multiple pathway components.^7–13^ These transcriptional responses can be dependent on the nature of the genotoxic insult and the cellular context and have been linked to changes in DNA repair capacity, mutagenesis, and cellular resistance to genotoxic stress.^9,10,14–17^

Beyond the cellular response to DNA damage, DNA repair requirements are also shaped by physiological cues and programs. Growth factors, cytokines, hormones, and variations in nutrient availability can profoundly alter cellular metabolism, transcriptional activity, and proliferative status.^3,18^ These alterations, together with the acquisition of new cellular functions, may impose distinct demands on the DNA repair machinery. Indeed, coordinated changes in the expression of components of multiple DNA repair pathways have been documented during cell cycle progression, exit from quiescence, cellular differentiation and tissue regeneration in the absence of experimentally induced DNA damage.^13,19–23^ Modulation of DNA repair factor expression may thus represent an integral component of physiological programs that shape cellular DNA repair capacity. However, how cells remodel their DNA repair repertoire to accommodate distinct physiological demands and how this remodeling contributes to specialized cellular functions remain poorly understood.

The activation of mature B lymphocytes presents a particularly complex challenge for the DNA repair machinery. In the periphery, mature naïve B cells reside in a quiescent state until they encounter their cognate antigen and receive appropriate co-stimulatory signals.^24,25^ This process triggers profound changes in metabolism, cellular growth, re-entry into the cell cycle, and rapid proliferation.^26–29^ Moreover, activated B cells further diversify their immunoglobulin (*Ig*) genes through somatic hypermutation (SHM) and class switch recombination (CSR).^25,30^ SHM introduces mutations that enable the generation of antibodies with higher antigen affinity, whereas CSR diversifies antibody effector functions without altering antigen specificity. Activated B cells can also form specialized anatomical structures in secondary lymphoid organs, known as germinal centers (GCs), where they undergo further clonal expansion and affinity-based selection with the support of follicular helper T cells, ultimately giving rise to memory B cells and antibody-secreting plasma cells.^24,25^ Collectively, these processes are essential for the establishment of protective and long-lasting humoral immunity. The B cell response is therefore characterized by a dynamic and diverse genotoxic landscape, shaped by metabolism-associated reactive oxygen species production, replication-associated stress, and programmed DNA damage.^25,31–36^ Thus, activated B cells face two fundamentally different demands on their DNA repair machinery: preserving genome integrity while enabling the deliberate modification of antibody genes.

At the molecular level, both SHM and CSR are initiated by activation-induced cytidine deaminase (AID), which deaminates cytosine residues within single-stranded DNA at *Ig* variable regions and *Ig* heavy chain switch regions, generating U:G mismatches.^25,30^ During SHM, replication across these lesions and their mutagenic processing by components of the base excision repair (BER), mismatch repair (MMR), and translesion synthesis (TLS) machineries generate mutations within both heavy and light chain *Ig* variable regions. During CSR, cytokine-regulated germline transcription (GLT) through *Ig* heavy chain switch (S) regions promotes their accessibility to AID and determines isotype selection.^37^ Processing of AID-induced lesions by BER and MMR factors leads to the formation of DNA double-strand breaks (DSBs) within the transcribed S regions. Resolution of these breaks, primarily by nonhomologous end joining (NHEJ) and to a lesser extent by alternative end joining (A-EJ), results in the replacement of the expressed heavy chain constant region with a downstream constant region encoding a new Ig isotype.^38,39^ Thus, DNA repair activities that normally serve to preserve genetic information are selectively exploited in activated B cells to promote mutagenic and recombinogenic processing of DNA lesions at *Ig* loci.

Extensive work has established the molecular functions of numerous DNA repair factors in SHM and CSR.^25,30,38,39^ More recent studies have highlighted how modulation of their abundance can influence the processing and outcome of AID-induced DNA lesions during antibody diversification.^40–44^ Increased expression of selected repair factors has also been documented in GC B cells and following T cell-mediated B cell activation *ex vivo*.^45–47^ Together, these findings raise the broader question of how the DNA repair repertoire is transcriptionally remodeled during B cell activation to accommodate the simultaneous demands of genome maintenance and antibody diversification.

Here, we assembled a comprehensive, literature-based and mechanistically curated collection of mammalian DNA repair proteins and associated signaling factors, termed the DNA Repair Universe. By integrating time-resolved transcriptomic and quantitative proteomic analyses, we uncover a temporally organized and selective program of DNA repair remodeling during B cell activation, conserved across distinct activation conditions and between mouse and human B cells. This response encompasses distinct phases of preferential preservation and induction of DNA repair gene expression, with widespread transcriptional upregulation across all DNA repair pathways alongside selective repression of individual factors. Importantly, we demonstrate the functional and mechanistic significance of early transcriptional repression for antibody diversification. Together, our findings establish transcriptional remodeling of the DNA repair repertoire as an integral feature of B cell activation and reveal the biological significance of selectively regulating its components to meet the changing demands of the B cell response.

## Results

### Global transcriptional reprogramming during B cell activation

To investigate how DNA repair is regulated during B cell activation, we used an established *ex vivo* system based on purified mouse splenic B cells. This system recapitulates key processes associated with physiological B cell activation while allowing precise control over the composition and state of the starting population, activation signals, and timing of the response. Specifically, we selected LPS-based stimulation conditions that induce robust cellular growth, exit from quiescence and proliferation, differentiation toward a plasmablast-like state, and efficient isotype diversification to IgG1 (LPS and IL-4, LI) or IgG2b (LPS, BAFF and TGFβ) (Fig. 1A).^48,49^

**Figure 1.**
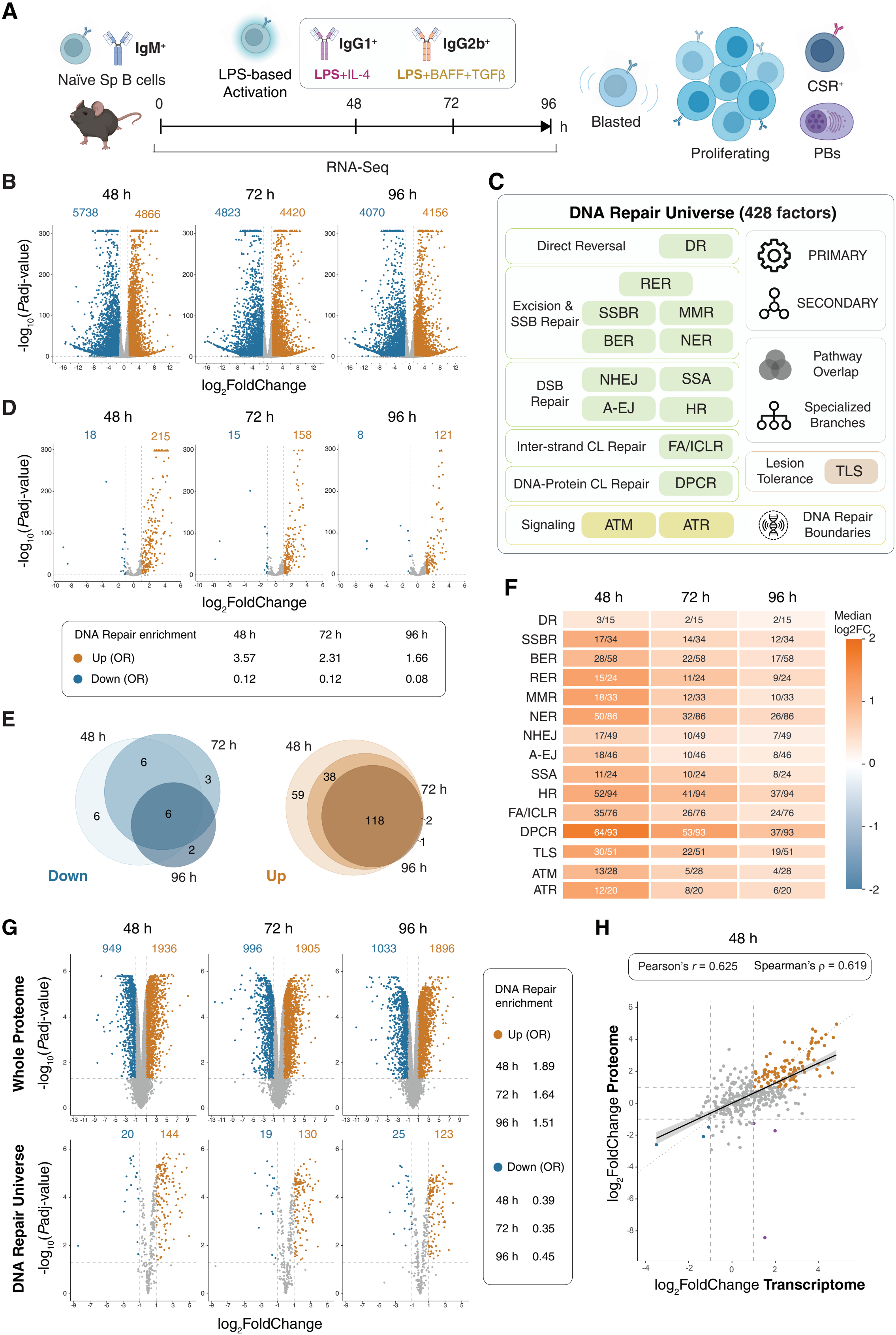
B cell activation drives upregulation of DNA repair factors across all pathways. A) Experimental design and activation of primary mouse splenic B cells under distinct LPS-based stimulation conditions, followed by RNA-seq analysis at 0, 48, 72, and 96 h. Log2FC values were calculated for each activation time point relative to resting B cells (0 h). B) Volcano plots showing whole transcriptome differential gene expression following LPS and IL-4 (LI) stimulation relative to resting B cells. Significantly upregulated (orange) and downregulated (blue) genes were defined by an adjusted *P* value ≤ 0.05 and log2FC ≥ 1 or ≤ −1, respectively. The number of significantly upregulated and downregulated genes is indicated at the top of each plot. Data points are represented as circles for genes with non-zero adjusted *P* values and as triangles for genes with adjusted *P* values of zero (plotted at the upper limit of the y-axis). Experiment performed with 3 biological replicates. C) Schematic representation of the curated DNA Repair Universe and its organization into 15 functional categories, comprising 12 DNA repair pathways, TLS, and ATM- and ATR-dependent repair signaling. D) Differential expression of DNA Repair Universe genes following LI stimulation relative to resting B cells. Top: Volcano plots. Differential expression criteria and graphical conventions are as described in panel B. Bottom: Enrichment or depletion of upregulated and downregulated DNA repair genes relative to the remaining evaluable transcriptome, expressed as odds ratios (ORs). For upregulation, the 95% confidence intervals were 2.93-4.35, 1.88-2.83, and 1.33-2.06 (adjusted *P* = 3.38 x 10^-35^, 5.01 x 10^-15^, and 9.08 x 10^-6^); for downregulation, 0.07-0.19, 0.07-0.20, and 0.03-0.16 (adjusted *P* = 1.21 x 10^-34^, 2.24 x 10^-28^, and 4.11 x 10^-28^), respectively. E) Venn diagrams showing the temporal overlap of significantly upregulated and downregulated DNA repair genes, defined as in panel B. F) Transcriptional regulation of the 15 DNA Repair Universe categories following LI stimulation relative to resting B cells. Heatmap colors represent the median log2FC across all measured genes assigned to each category, while numerical annotations indicate the number of significantly upregulated genes relative to the total number of measured genes in that category. G) Left: Volcano plots showing differential protein abundance across the whole proteome and within the DNA Repair Universe (upper and lower rows, respectively) following LI stimulation at the indicated time points relative to resting B cells. Proteins with significantly increased or decreased abundance were defined by an adjusted *P* value ≤ 0.05 and log2FC ≥ 1 or ≤ −1, respectively. The number of proteins in each group is indicated at the top of each plot. Right: Enrichment or depletion of DNA repair proteins with increased or decreased abundance relative to the remaining evaluable proteome, expressed as ORs. For increased abundance, the 95% confidence intervals were 1.52-2.35, 1.31-2.04, and 1.20-1.89 (adjusted *P* = 6.11 x 10^-8^, 2.17 x 10^-5^, and 3.14 x 10^-4^); for decreased abundance, 0.23-0.61, 0.21-0.56, and 0.29-0.68 (adjusted *P* = 1.16 x 10^-5^, 1.14 x 10^-6^, and 3.27 x 10^-5^), respectively. Experiment performed with 3 biological replicates. H) Linear regression analysis of log2FC values for all 380 jointly measurable DNA Repair Universe genes at the transcript and protein levels at 48 h following LI stimulation relative to resting B cells. All genes were included irrespective of statistical significance or fold-change magnitude. Grey horizontal and vertical lines indicate log2FC thresholds of −1 and +1. Blue and orange data points indicate concordant downregulation and upregulation, respectively, with |log2FC| ≥ 1 at both molecular levels. Purple data points indicate opposite-direction responses meeting the same fold-change threshold at both levels. Grey data points represent all other responses. The black line represents the linear regression fit, with grey shading indicating the 95% confidence interval. Pearson’s (*r*) and Spearman’s (ρ) correlation coefficients are indicated, with corresponding *P* values of 1.22 x 10^-42^ and 1.25 x 10^-41^, respectively.

To characterize the transcriptional response to these stimuli, we performed RNA sequencing (RNA-seq) at 48, 72 and 96 h after activation, using resting B cells (0 h) as reference (Fig. 1A). Principal component analysis (PCA) revealed a clear separation between resting and activated B cells, with distinct transcriptional profiles associated with the two stimulation conditions and successive time points (Fig. S1A). As expected,^27,47,50–53^ both conditions induced extensive transcriptional remodeling, with comparable numbers of genes significantly upregulated and downregulated at each time point (Fig. 1B, Fig. S2A and Tables S1 and S2).

Functional enrichment analysis further revealed extensive remodeling of biological processes under both stimulation conditions (Fig. S1B). In line with the known biological changes accompanying B cell activation,^27,29,47,51,54^ upregulated modules were linked to cell cycle progression, DNA replication, and mitosis, together with nucleotide biosynthesis, transcriptional regulation, and protein homeostasis. In contrast, downregulated modules showed a more heterogeneous distribution, encompassing immune signaling, inflammatory responses, cell adhesion, and other cellular functions. Although these broad responses were shared between the two stimulation conditions, their temporal patterns differed, particularly at 96 h.

Together, these findings highlight the extensive transcriptional reprogramming underlying the functional transition of resting B cells toward activated, proliferating, and differentiating states.

### A DNA Repair Universe enabling system-wide analysis of DNA repair regulation

Among the functional modules identified in our global transcriptomic analysis, three were associated with DNA repair: DNA repair (LI.M76) and mismatch repair I and II (LI.M22.0 and LI.M22.1, respectively).^55^ All three showed predominantly positive transcriptional responses under both stimulation conditions, particularly at 48 h (Fig. S1B). However, these predefined modules comprised relatively small gene sets (22, 27, and 13 genes, respectively), with considerable overlap and a strong representation of factors involved in DNA replication, repair-associated DNA synthesis, and cell cycle regulation (Fig. S1C). This raised the question of whether their transcriptional upregulation primarily reflected the proliferative response of activated B cells or extended more broadly across distinct DNA repair mechanisms.

To investigate DNA repair regulation comprehensively, we integrated existing database annotations with an independent, mechanistically informed literature curation of factors involved in the major mammalian DNA repair pathways (see Materials and Methods). We termed the resulting collection the DNA Repair Universe to reflect the breadth and evolving nature of DNA repair mechanisms (Fig. 1C). We organized the DNA Repair Universe around 12 distinct DNA repair pathways, encompassing mechanisms responsible for the recognition, processing, and repair of different classes of DNA lesions. These range from direct reversal (DR)^56^ of specific chemical modifications without disruption of the DNA backbone to mechanisms that restore the integrity of individual DNA strands, generally preserving the complementary strand as a source of genetic information. Single-strand break repair (SSBR)^57,58^ restores strand continuity, while BER^59,60^ removes altered or inappropriate bases and repairs abasic sites. Ribonucleotide excision repair (RER)^61,62^ removes ribonucleotides embedded in DNA, whereas MMR^63,64^ corrects base mismatches and insertion/deletion loops. Nucleotide excision repair (NER)^65,66^ removes structurally diverse, helix-distorting lesions, including UV photoproducts and bulky chemical adducts. More complex lesions, such as DSBs and interstrand crosslinks (ICLs), require distinct repair mechanisms. DSBs are repaired through NHEJ^67,68^, A-EJ^69,70^, single-strand annealing (SSA)^71,72^, or homologous recombination (HR)^71,73,74^. ICLs, which covalently link the two DNA strands, require coordinated processing through the Fanconi anemia/interstrand crosslink repair (FA/ICLR) pathway^75,76^. Finally, we included DNA-protein crosslink repair (DPCR)^77,78^ as a distinct category encompassing mechanisms that remove covalently trapped proteins from DNA, often in coordination with other repair processes.

Although DNA repair pathways address distinct classes of lesions through different mechanisms, they frequently share molecular components. Some repair processes also involve the coordinated action of several pathways, as in FA-dependent ICL repair, which integrates lesion unhooking, TLS, and HR. In addition, individual pathways can operate through distinct mechanistic branches, such as short- and long-patch BER or global genome and transcription-coupled NER. We therefore preserved experimentally supported membership in multiple pathways. Importantly, each gene-pathway relationship was evaluated independently to account for potentially different functions of the same factor across repair mechanisms.

Repair of the underlying DNA lesion was used as the criterion to define the boundaries of the DNA Repair Universe. Accordingly, we did not include mechanisms of replication fork maintenance and restart or DNA damage tolerance, such as template switching, replication-fork remodeling, and repriming, as separate categories. Factors participating in these processes were nevertheless included when their contribution to a defined DNA repair pathway was experimentally supported. An exception was made for TLS, a distinct DNA damage-tolerance mechanism that allows DNA synthesis across damaged templates without necessarily removing the underlying lesion.^79,80^ Its inclusion was motivated by the established contribution of TLS polymerases to the mutagenic processing of AID-induced DNA lesions during SHM.^25,30^

We also included ATM- and ATR-dependent signaling as two distinct categories because these kinases coordinate multiple DNA repair processes.^81–83^ Given their broader roles in the DNA damage response, we restricted these categories to signaling mechanisms with experimentally supported contributions to DNA repair, excluding checkpoint, cell fate, and general stress responses without demonstrated repair-directed functions. Other regulatory mechanisms, including DNA-PKcs-, PARP-, and ubiquitin-dependent regulation, were represented within the individual repair pathways to which they contribute.

To capture the broader functional organization of DNA repair, our literature curation considered both established canonical repair factors and less conventionally recognized proteins with experimentally supported contributions to individual pathways. We distinguished factors directly participating in the active repair reaction (primary) from those providing productive regulatory or accessory functions (secondary). This distinction reflects their mechanistic roles rather than their biological importance or the strength of the supporting evidence. Classification was assigned independently for each gene-pathway relationship, allowing the same factor to contribute directly to one repair mechanism while supporting another through regulatory or accessory functions. The literature curation strategy and mechanistic criteria governing pathway membership and classification are described in detail in Materials and Methods.

The resulting DNA Repair Universe comprises 428 unique genes assigned to 15 functional categories, including 12 DNA repair pathways, TLS, and ATM- and ATR-dependent repair signaling. As factors can participate in multiple pathways, this gene collection accounts for 734 gene-category assignments, comprising 457 primary, 228 secondary, and 49 repair-directed signaling assignments (Table S3). This literature-curated and mechanistically annotated framework provides the basis for a system-wide analysis of DNA repair regulation across distinct repair pathways and their associated regulatory components.

### B cell activation drives transcriptional upregulation across all DNA repair pathways

To investigate the transcriptional regulation of DNA repair during B cell activation, we analyzed the expression dynamics of genes within the DNA Repair Universe. In contrast to the relatively balanced transcriptional response observed genome-wide, DNA repair genes showed a marked predominance of upregulation over downregulation at all three time points under both stimulation conditions (Fig. 1D and S2B). To determine whether this response differed from the broader transcriptional remodeling accompanying activation, we compared the frequency of upregulated and downregulated DNA repair genes with that of the remaining transcriptome. At 48 h, DNA repair factors were significantly overrepresented among upregulated genes following both LI (odds ratio (OR) = 3.57) and LPS, BAFF, and TGFβ stimulation (OR = 3.13), while underrepresented in the downregulated set (OR = 0.12 and 0.08, respectively). Enrichment for upregulation progressively declined over time under both stimulation conditions, particularly following LPS, BAFF, and TGFβ stimulation at 96 h, when primary B cell cultures approach the end of their *ex vivo* lifespan. Importantly, downregulation remained significantly depleted under both stimulation conditions at all time points (Fig. 1D and S2B). Temporal overlap analysis revealed a substantial population of DNA repair genes consistently upregulated across all three time points, indicating a sustained transcriptional response despite its progressive attenuation, whereas downregulation involved a considerably smaller and less persistent set of genes (Fig. 1E and S2C). Preferential upregulation of DNA repair genes was also observed following stimulation with LPS alone (Fig. S2, D to F and Table S4), establishing widespread DNA repair gene upregulation as a common feature of LPS-mediated B cell activation.

We next examined how this transcriptional response was distributed across the individual DNA repair pathways and associated functional categories. Pathway-level analysis revealed widespread transcriptional upregulation across the 12 DNA repair pathways, extending to TLS and ATM- and ATR-dependent repair signaling (Fig. 1F and S2G). Although the overall response was predominantly positive, both the median log2FC and the proportion of significantly upregulated genes varied across categories, revealing differences in the magnitude and extent of transcriptional induction among distinct DNA repair mechanisms. Together, these findings demonstrate that B cell activation is accompanied by broad transcriptional remodeling of the DNA repair machinery and its associated regulatory components, rather than selective induction of a limited subset of repair pathways.

To determine whether the widespread transcriptional remodeling of the DNA repair repertoire was reflected at the protein level, we performed quantitative proteomic analysis of resting and LI-stimulated B cells at 48, 72, and 96 h (Fig. 1G, S3, and Table S5). Increases in protein abundance predominated across the global proteome. However, DNA repair factors were significantly overrepresented among proteins with increased abundance and underrepresented among those with reduced levels at all three time points (Fig. 1G). These findings are consistent with the preferential transcriptional upregulation of DNA repair genes observed during B cell activation. We next examined the correspondence between transcriptional and protein-level changes among DNA repair factors quantified at both molecular levels under matched activation conditions. Comparison of log2FC values revealed substantial concordance between changes in transcript and protein abundance at 48 h (Fig. 1H; Pearson’s r = 0.625, Spearman’s ρ = 0.619), with positive correlations maintained at 72 and 96 h (Table S5). This concordance encompassed both induction and repression, with only a small subset of DNA repair factors exhibiting significant opposite-direction responses at the two molecular levels.

Together, these findings establish widespread and preferential transcriptional upregulation across all DNA repair pathways as a common feature of LPS-mediated B cell activation and demonstrate that this response is broadly reflected at the protein level.

### Activation-induced DNA repair remodeling is independent of AID-initiated programmed DNA damage

To determine whether the widespread transcriptional upregulation of DNA repair factors upon B cell activation occurs in response to AID-initiated DNA damage, we analyzed gene expression in primary *Aicda*^−/−^ B cells at 48 h following LI stimulation. As observed in WT B cells (Fig. 1B), activation induced extensive genome-wide transcriptional remodeling in AID-deficient B cells (Fig. 2A and Table S6). However, relative to the remaining transcriptome, DNA repair genes were significantly overrepresented among upregulated genes (OR = 3.51) and underrepresented in the downregulated set (OR = 0.12) (Fig. 2A and Table S6). Furthermore, WT and *Aicda*^−/−^ B cells displayed a strong correlation in the transcriptional responses of individual DNA repair genes (ρ = 0.986; Fig. 2B). Of the 426 jointly measurable DNA repair genes, only 16 met the differential-expression criteria in one genotype but not the other, despite being significantly regulated in the same direction in both genotypes (Table S6).

**Figure 2.**
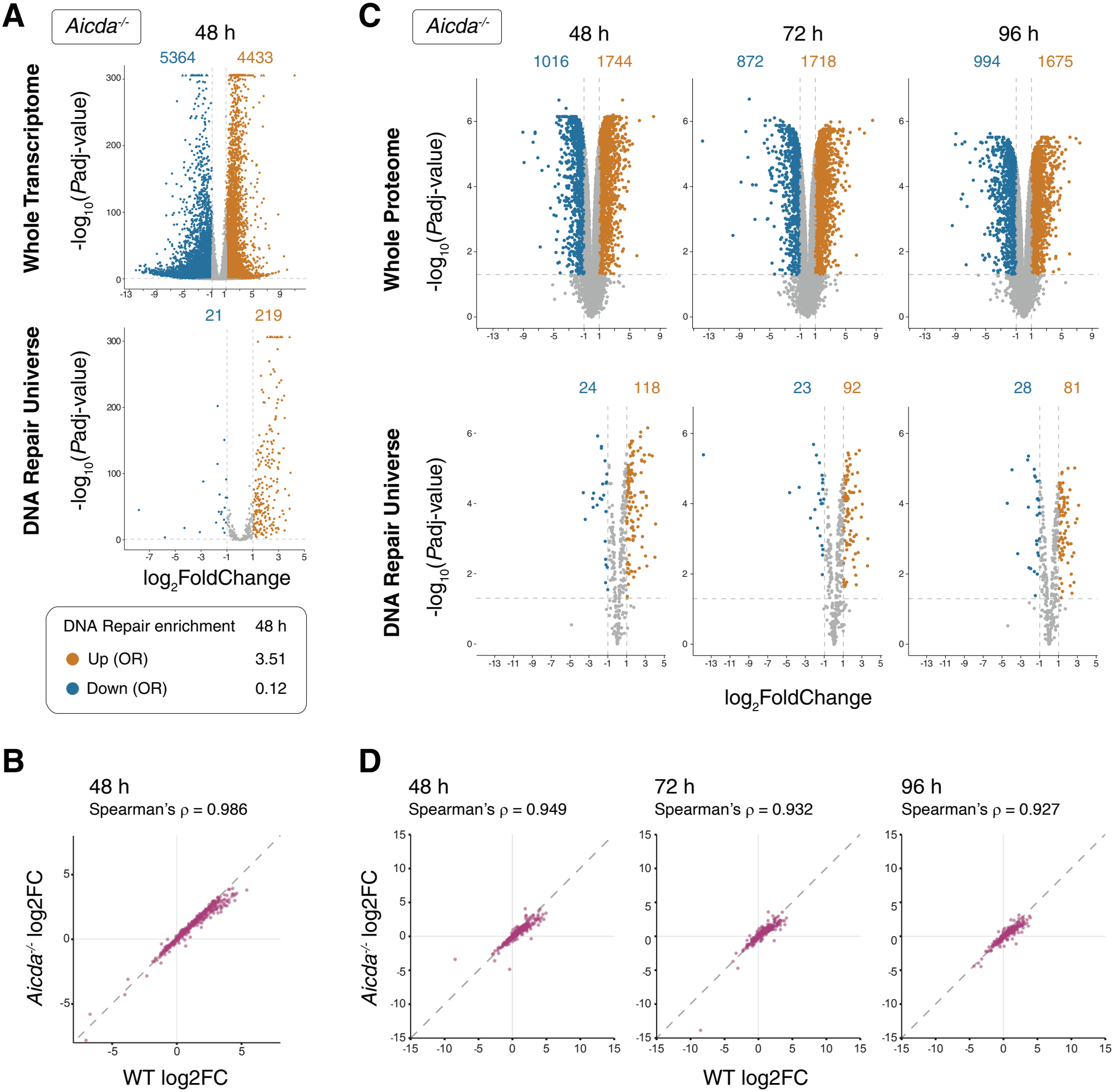
Activation-induced DNA repair remodeling is independent of AID-initiated programmed DNA damage. A) Differential gene expression in primary mouse *Aicda^−/−^* B cells at 48 h following LPS and IL-4 (LI) stimulation relative to resting B cells. Top: Volcano plots showing transcriptional changes across the whole transcriptome and within the DNA Repair Universe. Differential expression criteria and graphical conventions are as described in Fig. 1B. Bottom: Enrichment or depletion of upregulated and downregulated DNA repair genes relative to the remaining evaluable transcriptome, expressed as ORs, as described in Fig. 1D. The 95% confidence intervals were 2.88-4.28 for upregulation and 0.08-0.19 for downregulation (adjusted *P* = 1.93 x 10^-35^ and 1.22 x 10^-36^, respectively). Experiment performed with 3 biological replicates. B) Gene-level concordance of DNA repair transcriptional responses between WT and *Aicda^−/−^* B cells following LI stimulation. Scatterplot compares log2FC values relative to resting B cells of the corresponding genotype for all 426 jointly measurable DNA Repair Universe genes at 48 h. Each point represents one gene. Spearman correlation coefficient (ρ) is indicated. C) Volcano plots showing differential protein abundance across the whole proteome and within the DNA Repair Universe (upper and lower rows, respectively) in *Aicda^−/−^* B cells following LI stimulation at the indicated time points relative to resting B cells. Differential protein abundance criteria are as described in Fig. 1G. Experiment performed with 3 biological replicates. D) Concordance of DNA repair protein abundance changes between WT and *Aicda^−/−^* B cells following LI stimulation. Scatterplots compare log2FC values relative to resting B cells of the corresponding genotype for all jointly measurable DNA Repair Universe proteins at 48, 72, and 96 h. The correlation analyses included 397 protein entries at each time point. Each point represents one protein. Spearman correlation coefficients (ρ) are indicated in each plot.

We next examined whether the conservation of the transcriptional response in the absence of AID also extended to the protein level. Quantitative proteomic analysis of resting and LI-stimulated *Aicda*^−/−^ B cells at 48, 72, and 96 h revealed a predominance of increased protein abundance across the global proteome (Fig. 2C and Table S5). Consistent with our observations in WT B cells (Fig. 1G), this trend was considerably more pronounced among DNA repair factors (Fig. 2C, S3, and Table S5). In addition, protein-level responses of individual DNA repair factors were highly concordant between WT and *Aicda*^−/−^ B cells (Fig. 2D; ρ = 0.949, 0.932, and 0.927 at 48, 72, and 96 h, respectively). As observed at the transcriptional level, most apparently genotype-specific protein responses reflected differences in the magnitude rather than the direction of regulation (66–72% across the three time points; Table S5).

**Figure 3.**
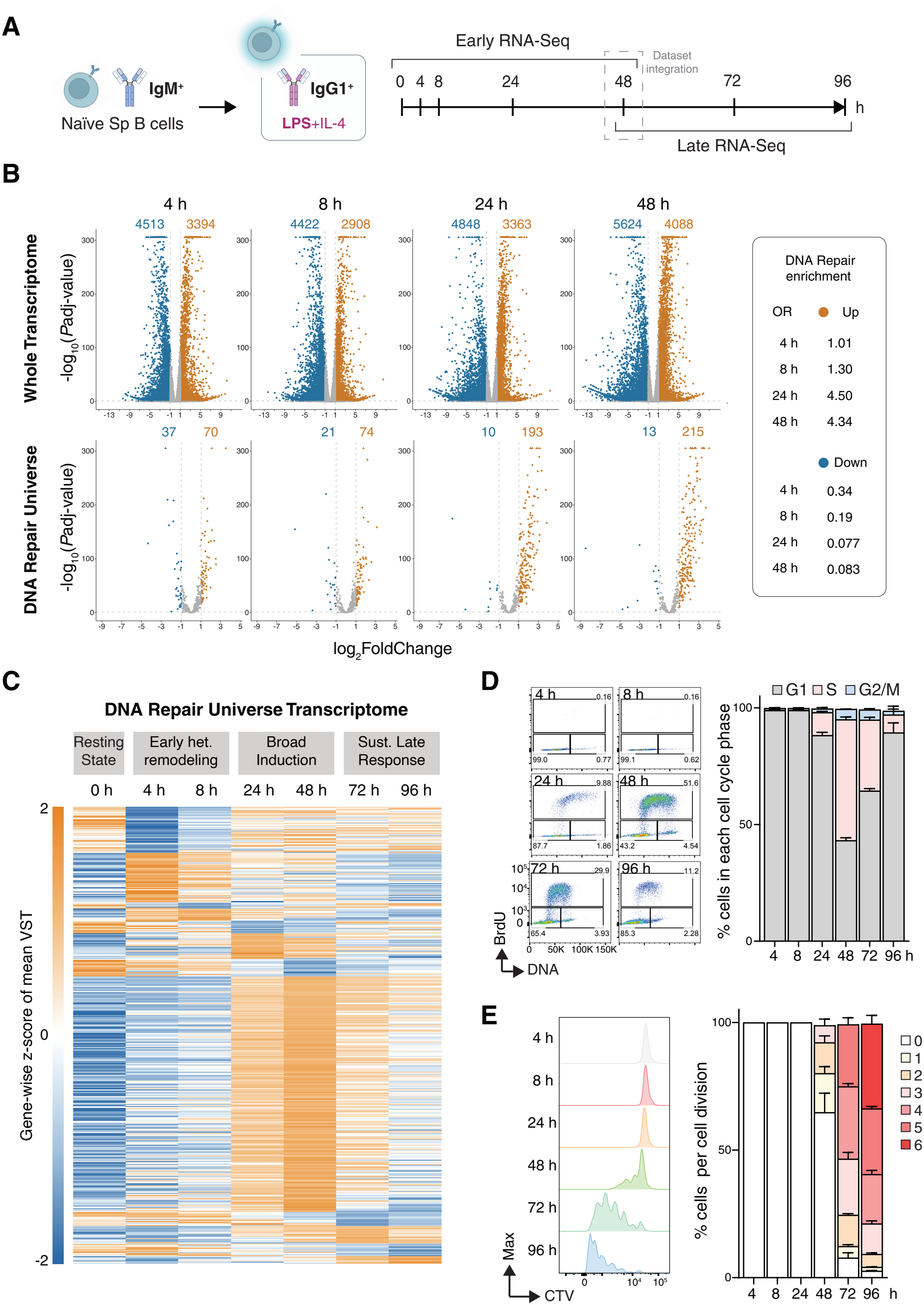
Transcriptional regulation of DNA repair undergoes a temporal shift during B cell activation. A) Experimental design of the LPS and IL-4 activation time course in primary mouse splenic B cells, depicting early and late RNA-seq sampling and data integration. Log2FC values were calculated for each activation time point relative to resting B cells (0 h). B) Differential gene expression at 4, 8, 24, and 48 h relative to resting B cells. Left: Volcano plots showing transcriptional changes across the whole transcriptome (top) and within the DNA Repair Universe (bottom). Differential expression criteria and graphical conventions are as described in Fig. 1B. Experiment performed with 3 biological replicates. Right: Enrichment or depletion of upregulated and downregulated DNA repair genes relative to the remaining evaluable transcriptome, expressed as ORs. For upregulation, the 95% confidence intervals were 0.77-1.31, 1.00-1.68, 3.68-5.49, and 3.56-5.29 (adjusted *P* = 0.947, 0.0546, 8.54 x 10^-46^, and 5.08 x 10^-46^); for downregulation, 0.23-0.47, 0.12-0.29, 0.037-0.144, and 0.044-0.143 (adjusted *P* = 1.05 x 10^-12^, 1.95 x 10^-21^, 3.11 x 10^-35^, and 2.66 x 10^-40^), respectively. C) Temporal expression dynamics of DNA Repair Universe genes from 0 to 96 h. The heatmap displays gene-wise standardized, batch-adjusted variance-stabilizing transformed (VST) expression values for 426 measurable genes. Genes were ordered according to the time point of their largest absolute expression change relative to resting B cells, without clustering. Orange and blue indicate expression above and below each gene’s mean across the seven time points, respectively. The annotations above the heatmap provide an interpretative summary of the major phases of transcriptional remodeling. D) Cell cycle distribution during B cell activation, assessed by BrdU incorporation and DNA content analysis. Left: Representative flow-cytometry profiles. Right: Quantification of the proportions of cells in G1, S, and G2/M phases across two independent experiments (n = 4 biological replicates). E) Cell division kinetics during B cell activation, assessed by CellTrace Violet dilution. Left: Representative flow-cytometry profiles showing successive cell divisions. Right: Quantification of the proportions of cells in each division generation across two independent experiments (n = 4 biological replicates). Data in panels D and E are presented as mean ± SD, with only the upper SD error bars displayed for clarity.

Notably, no DNA repair factor met the criteria for differential expression or abundance in opposite directions between the two genotypes (Tables S5 and S6). Together, these findings demonstrate that the widespread DNA repair remodeling accompanying B cell activation does not arise as a consequence of AID-initiated programmed DNA damage.

### Early preservation of DNA repair gene expression precedes S-phase entry and preferential transcriptional induction

To determine when the widespread transcriptional upregulation of DNA repair genes emerges during B cell activation, we extended our RNA-seq analysis of LI-stimulated primary B cells to earlier time points (4, 8, and 24 h) (Fig. 3A). Despite extensive genome-wide transcriptional changes at 4 and 8 h, DNA repair genes were not significantly enriched among upregulated genes relative to the remaining transcriptome (OR = 1.01 and 1.30, respectively; Fig. 3B and Table S7). In contrast, DNA repair genes were already significantly underrepresented among downregulated genes at both time points (OR = 0.34 and 0.19, respectively), indicating that their expression was preferentially maintained despite the widespread transcriptional downregulation accompanying early activation. By 24 h, DNA repair genes became strongly overrepresented in the upregulated fraction (OR = 4.50), comparable to 48 h (OR = 4.34), while downregulation remained markedly depleted (OR = 0.08).

To further characterize the dynamics of DNA repair transcriptional regulation, we next integrated the early and late RNA-seq datasets and examined the expression profiles of DNA Repair Universe genes across the complete 0-96 h time course (Fig. 3C, S4, A and B, and Table S7). This analysis revealed heterogeneous transcriptional changes during the first 4-8 h, followed by a broad increase in relative DNA repair gene expression at 24-48 h, consistent with the preferential upregulation identified by differential-expression analysis (Fig. 3B). Together, these findings reveal a temporal shift in DNA repair transcriptional regulation during B cell activation, from early protection against downregulation to widespread preferential upregulation.

**Figure 4.**
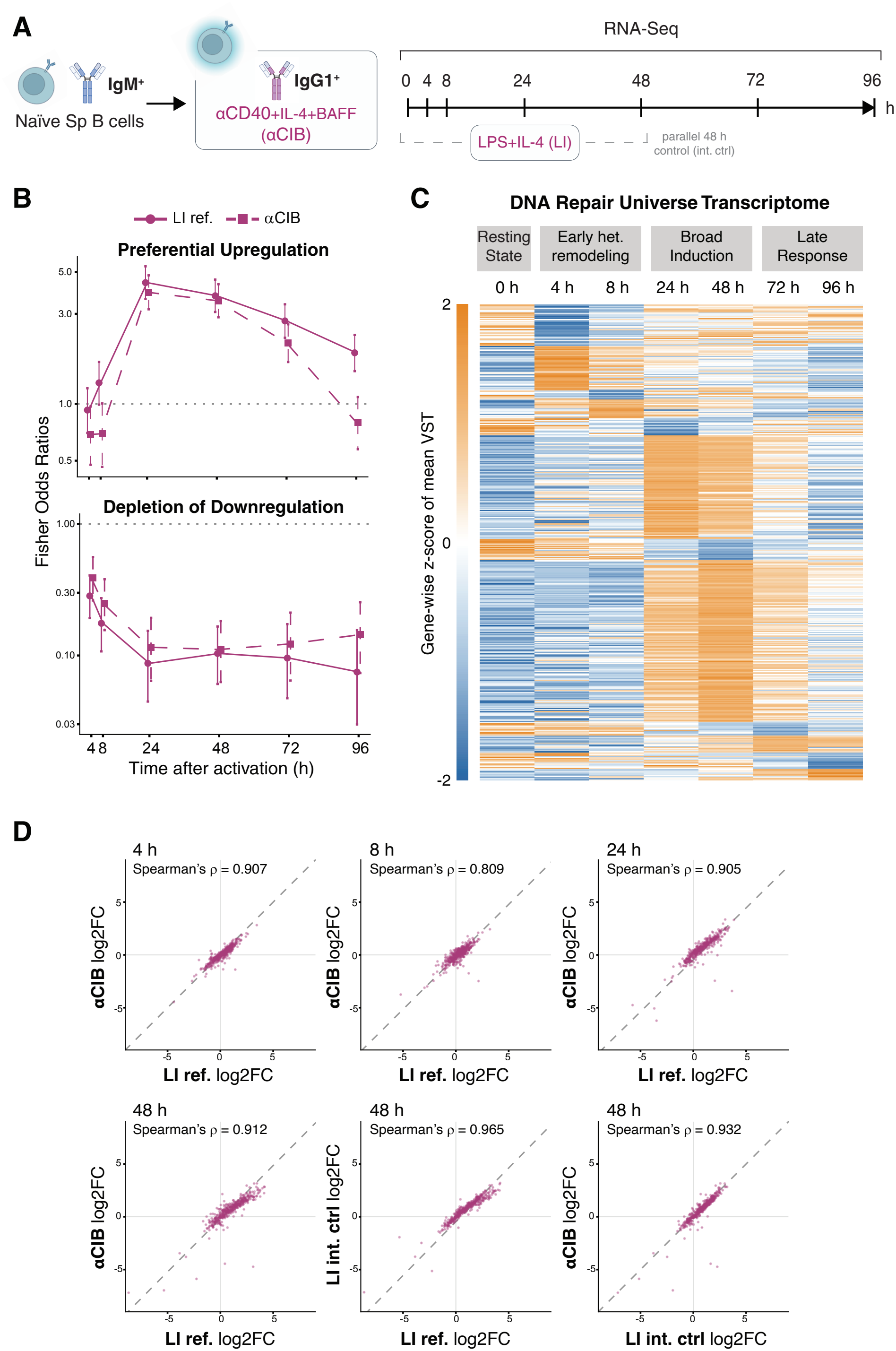
DNA repair transcriptional remodeling is conserved following CD40-mediated B cell activation. A) Experimental design of primary mouse splenic B cell activation with anti-CD40, IL-4, and BAFF (αCIB) followed by RNA-seq analysis from 0 to 96 h. Parallel stimulation with LPS and IL-4 (LI) at 48 h was included as an internal control (int. ctrl). B) Temporal enrichment or depletion of upregulated and downregulated DNA Repair Universe genes relative to the remaining evaluable transcriptome following LI reference (ref.) and αCIB stimulation, expressed as ORs, with error bars indicating 95% confidence intervals. The LI ref. dataset corresponds to the LPS and IL-4 activation time course presented in Fig. 3, analyzed using the combined early and late RNA-seq datasets with batch included in the DESeq2 model (see Materials and Methods). Differential expression criteria are as described in Fig. 1B. C) Temporal expression dynamics of DNA Repair Universe genes following αCIB stimulation from 0 to 96 h. The heatmap displays gene-wise standardized VST expression values for 426 measurable genes, ordered according to the time point of their largest absolute expression change relative to resting B cells, without clustering. Orange and blue indicate expression above and below each gene’s mean across the seven time points, respectively. The annotations above the heatmap provide an interpretative summary of the major phases of transcriptional remodeling. D) Gene-level concordance of DNA repair transcriptional responses following LI and αCIB stimulation. Scatterplots compare log2FC values relative to resting B cells for 426 measurable DNA Repair Universe genes at 4, 8, 24, and 48 h. The two additional 48 h comparisons assess reproducibility between the LI ref. dataset and the LI int. ctrl, and concordance between the LI int. ctrl and αCIB stimulation within the same experiment. Each point represents one gene. Spearman correlation coefficients (ρ) are indicated in each plot.

We next investigated how the temporal regulation of DNA repair genes relates to cell cycle entry and proliferation during B cell activation. BrdU incorporation and DNA content analysis revealed negligible S-phase entry during the first 4-8 h, increasing to approximately 10% at 24 h and 50% at 48 h (Fig. 3D). Consistently, CellTrace Violet analysis showed that cell division was largely absent through 24 h, with divided populations emerging at 48 h and progressing through successive generations at later time points (Fig. 3E). Together, these findings demonstrate that the onset of DNA repair transcriptional remodeling precedes the extensive DNA replication and cell division associated with later B cell activation.

### DNA repair transcriptional remodeling is conserved during CD40-mediated B cell activation

We next determined whether the temporally organized DNA repair transcriptional response identified following LPS-mediated B cell activation also occurs in a context more closely resembling T cell-dependent B cell responses. To do so, we stimulated primary mouse splenic B cells with anti-CD40, IL-4, and BAFF (αCIB) and performed RNA-seq across a 0–96 h activation time course (Fig. 4A). CD40 engagement mimics a key component of T cell-derived help during B cell activation and GC responses.^84–86^ Principal component analysis revealed progressive transcriptional changes over the activation time course, consistent with extensive genome-wide remodeling (Fig. S5A). As observed following LI stimulation, DNA repair genes were not preferentially enriched among upregulated genes at 4-8 h but were already significantly underrepresented among downregulated genes (Fig. 4B, S5B, and Tables S7 and S8). Preferential upregulation emerged by 24 h, became pronounced at 48 h, and subsequently attenuated at later time points, while downregulation remained comparatively depleted. Analysis of individual DNA repair gene expression trajectories further revealed heterogeneous early transcriptional changes followed by broad relative induction at 24-48 h (Fig. 4C). Together, these findings demonstrate that the temporal shift in DNA repair transcriptional regulation is conserved during CD40-mediated B cell activation.

To assess whether the conserved temporal response also reflected concordant regulation at the individual-gene level, we compared log2FC values between the two activation conditions at corresponding time points. This analysis revealed strong correlations in the transcriptional responses of individual DNA repair genes, with Spearman correlation coefficients ranging from 0.809 to 0.912 between 4 and 48 h (Fig. 4D and Tables S7 and S8). To further assess the reproducibility of these responses, we took advantage of the parallel LI-stimulated cultures included as an internal control in the CD40-mediated activation experiment. At 48 h, DNA repair gene regulation was highly correlated between the LI reference dataset from Fig. 3 and the parallel LI internal control (ρ = 0.965), as well as between the internal control and αCIB stimulation (ρ = 0.932). Importantly, despite this strong concordance in DNA repair gene regulation, direct comparison of the two stimulation conditions at 48 h revealed differences in broader transcriptional programs, including interferon, inflammatory, and cytokine-response signatures, consistent with their distinct upstream signaling mechanisms (Fig. S5C, Table S8).^87,88^ Together, these findings indicate that DNA repair transcriptional remodeling is conserved at both the temporal and individual-gene levels, despite differences in the broader transcriptional responses induced by the two activation conditions.

We next examined the temporal relationship between DNA repair transcriptional remodeling and cell-cycle progression during CD40-mediated B cell activation. BrdU incorporation and DNA content analysis revealed limited S-phase entry during the early activation period, followed by a progressive increase at later time points (Fig. S5D). Consistently, CellTrace Violet analysis showed that cell division occurred predominantly during the later stages of activation (Fig. S5E). Together, these findings indicate that, as observed following LPS-mediated activation, the early phase of DNA repair transcriptional remodeling precedes substantial DNA replication and cell division, while widespread preferential upregulation accompanies the transition toward proliferation.

### Persistent repression of specific DNA repair factors accompanies the widespread transcriptional induction

We next examined the temporal patterns of transcriptional regulation across the 15 DNA Repair Universe categories during B cell activation with either LI or αCIB (Fig. 5A and Table S9). Consistent with the two-phase response observed during B cell activation (Fig. 3, B and C and 4, B and C), pathway-level regulation was heterogeneous during the first 4-8 h. Positive median log2FC values were already evident for DPC repair, NER, and ATM signaling in both conditions, whereas HR, MMR, and SSA showed negative or near-zero medians. By 24-48 h, all categories exhibited positive median transcriptional responses under both stimulation conditions, consistent with the widespread pathway-level induction observed at later stages (Fig. 1F and S2G), although their magnitude varied considerably. DPC repair showed the strongest median response, with pronounced positive changes also observed for RER, TLS, NER, HR, and MMR, whereas direct reversal and NHEJ exhibited more modest changes.

**Figure 5.**
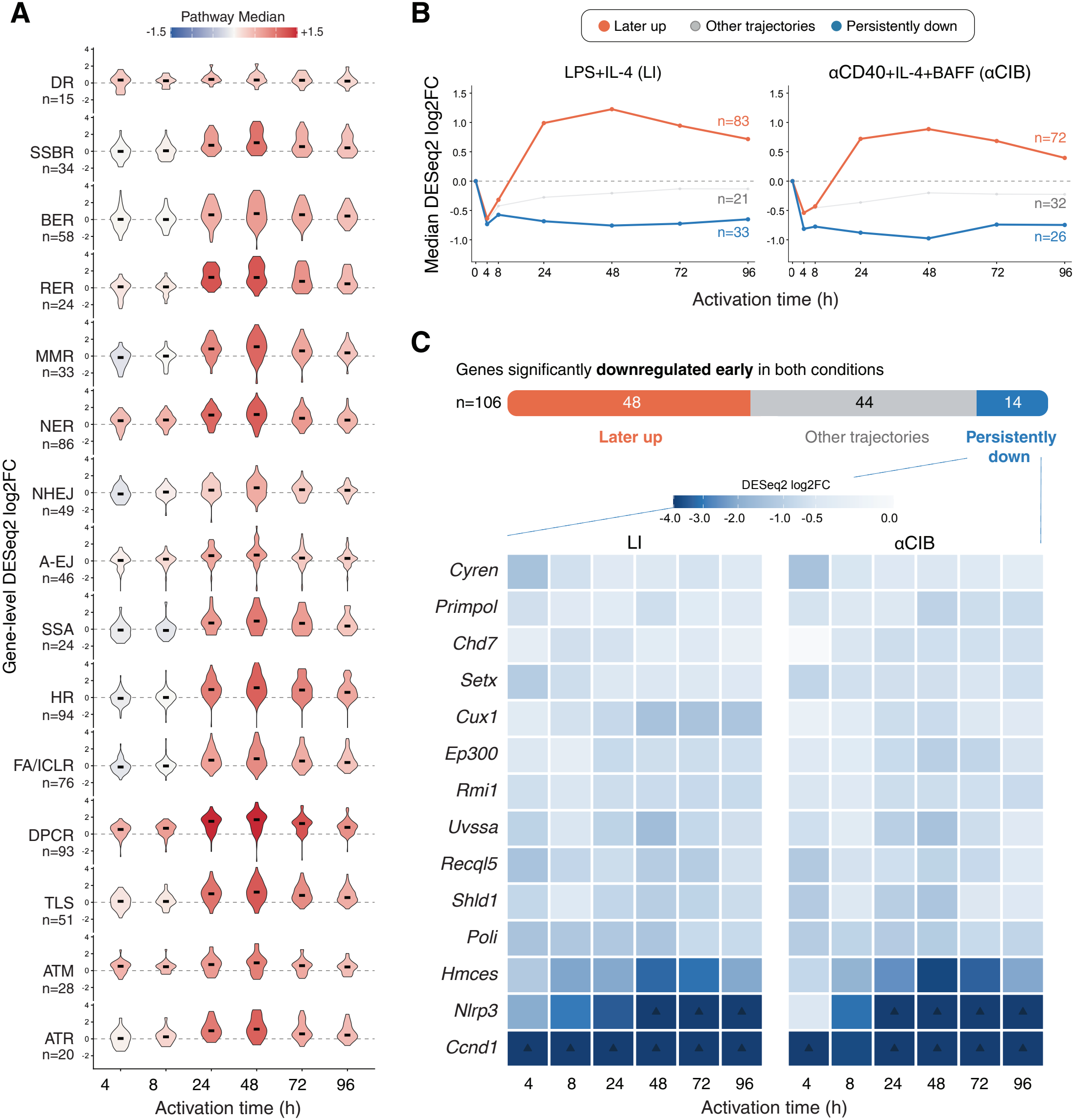
Persistent downregulation of DNA repair factors accompanies widespread transcriptional induction following B cell activation. A) Temporal transcriptional regulation of the 15 DNA Repair Universe categories following LPS and IL-4 stimulation (LI) relative to resting B cells. Violin plots show the distributions of gene-level log2FC values obtained from the combined early and late RNA-seq datasets using a batch-adjusted DESeq2 model. Black bars and violin colors indicate median log2FC values. Each DNA repair pathway comprises all its assigned genes, including those shared with other pathways. The number of measurable genes assigned to each category is indicated (n). B) Temporal expression trajectories of DNA Repair Universe genes significantly downregulated at 4 and/or 8 h following LI or anti-CD40, IL-4, and BAFF (αCIB) stimulation. Genes were independently classified in each condition according to their subsequent transcriptional responses: significant upregulation at one or more time points between 24 and 96 h (orange), significant downregulation at all four later time points (blue), or other/mixed responses (grey). Lines represent median DESeq2 log2FC values relative to resting B cells. The number of genes in each group is indicated (n). C) Transcriptional trajectories of the 106 genes significantly downregulated early in both LI and αCIB conditions. Top: Stacked bar showing the distribution of genes according to expression patterns at later time points. Bottom: heatmap displaying the temporal log2FC values of the 14 genes significantly downregulated at all four later time points (24, 48, 72, and 96 h) in both conditions. Heatmap colors represent DESeq2 log2FC using a nonlinear square-root-transformed scale capped at −4, with triangles indicating values below this limit. For panels B and C, significant regulation was defined by an adjusted *P* value < 0.05 and the direction of log2FC, without an additional fold-change threshold.

Although pathway medians summarized the overall transcriptional response, they did not fully capture the heterogeneity among individual repair factors. We therefore examined the expression changes of individual components of DNA repair machineries. Strong induction (log2FC ≥ 1) was evident in both conditions already at 4-8 h among primary factors involved in BER (*Ung, Tdg*), NER (*Ercc2, Gtf2h4*), and FA/ICL repair (*Faap100*), even where the corresponding pathway medians remained near zero or negative (Table S9). The transcriptional response also encompassed repair factors with established primary functions in multiple pathways, including components shared between HR and FA/ICL repair (*Rad51, Brca1, Fancd2*) and among HR, SSA, and FA/ICL repair (*Blm, Rmi2*) (Table S9). Secondary factors involved in repair regulation and accessory functions were likewise induced in both conditions, including *Aatf* (NHEJ) during early activation and *Hdac2* (NHEJ) and *Usp1* (HR, FA/ICL repair, TLS) at 24-48 h (Table S9). Finally, the particularly strong positive median response of the DPC repair category coincided with the early induction of proteasome components, extending to numerous additional subunits of the proteasome core and regulatory complexes at 24-48 h (Table S9).

Despite this widespread induction, individual repair components also exhibited substantial transcriptional repression (Fig. 5A). Strong early downregulation (log2FC ≤ −1) was observed in both conditions among several primary DNA repair factors, including components of direct reversal (*Mgmt*), BER (*Nthl1*), NHEJ (*Prkdc, Paxx, Polm, Dntt*), HR (*Gen1, Slx1b*), TLS (*Poli*), and DPC repair (*Fam111a*) (Table S9). To characterize this pattern of transcriptional repression more comprehensively, we analyzed the subsequent expression trajectories of all DNA Repair Universe genes significantly downregulated at 4 and/or 8 h following LI or αCIB stimulation, irrespective of fold-change magnitude or pathway classification (Fig. 5B). While many of these genes subsequently became upregulated, consistent with the broader shift toward transcriptional induction, a subset remained repressed at later stages (Fig. 5B). Among the 106 genes downregulated early under both stimulation conditions, 14 remained significantly repressed throughout the later activation period (Fig. 5C). These included direct components of DNA repair machinery involved in BER (*Cux1*), NER (*Uvssa*), HR, SSA, and FA/ICL repair (*Rmi1*), TLS (*Poli*), and A-EJ and DPC repair (*Hmces*), as well as regulatory or accessory factors associated with NHEJ (*Chd7, Shld1*), HR (*Nlrp3*;^89^), and A-EJ (*Ccnd1*;^90^) (Table S3).

Overall, these findings establish that transcriptional remodeling of the DNA repair program during B cell activation involves both widespread induction and sustained repression of a defined subset of repair factors.

### Dynamic HMCES regulation links DNA repair remodeling to antibody diversification

Our analysis revealed that *Hmces* was among the most strongly and persistently downregulated DNA repair genes. HMCES protects abasic sites in single-stranded DNA from cleavage by forming reversible covalent DNA-protein crosslinks, a function initially characterized in the context of DNA replication.^91–96^ Consistent with the pronounced downregulation of *Hmces* transcripts (Fig. 5C and 6A), HMCES protein abundance also decreased upon B cell activation, coinciding with the induction of AID expression (Fig. 6B).

**Figure 6.**
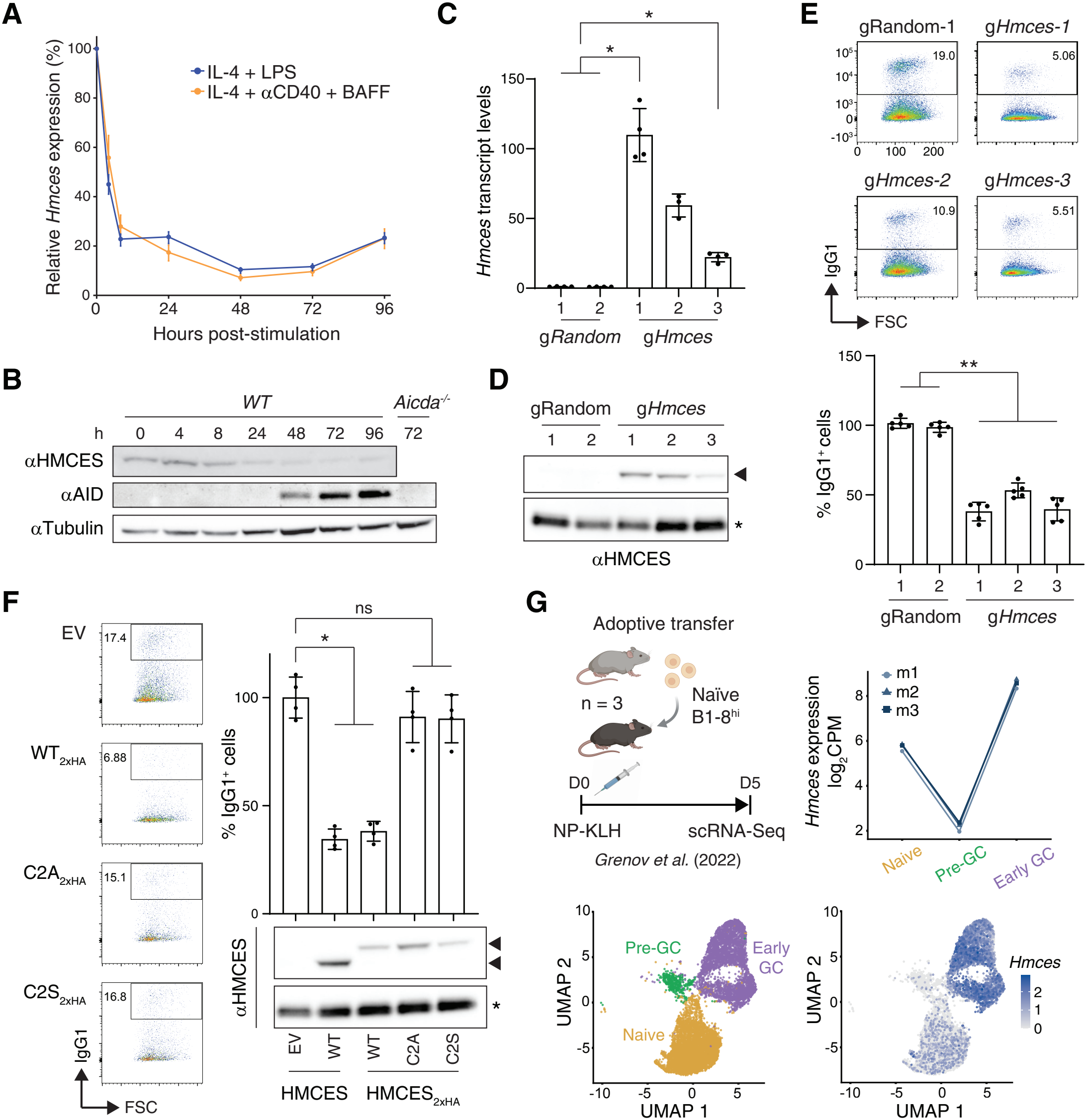
Dynamic regulation of HMCES links activation-induced DNA repair remodeling to antibody diversification. A) Temporal changes in *Hmces* transcript levels following LPS and IL-4 (LI) or anti-CD40, IL-4, and BAFF stimulation of primary mouse splenic B cells. DESeq2-normalized RNA-seq expression values from the datasets presented in Fig. 3 and Fig. 4 were expressed relative to resting B cells (0 h), set to 100% (n = 3 biological replicates per condition). Error bars were calculated using the standard error of the log2FC values obtained from DESeq2. B) Western blot analysis of HMCES protein levels in wild-type (WT) and *Aicda^−/−^* primary mouse B cells at the indicated time points following LI activation. Data are representative of two independent experiments. C) Reverse transcription quantitative PCR (RT-qPCR) analysis of *Hmces* expression in enhanced GFP (eGFP)^+^-sorted *Rosa26^dCas^*^9^*^-SunTag^* B cells following 24 h of anti-CD180 treatment, viral transduction, and subsequent stimulation with LI for 42 h. The viral constructs co-expressed eGFP and guide RNA targeting the *Hmces* locus (g*Hmces*) or a control sequence absent from the mouse genome (gRandom). Data summarize two independent experiments, with each point representing an individual mouse (n ≥ 3 biological replicates per condition). Expression values are presented as fold changes relative to the mean of the two corresponding gRandom controls within each biological replicate, which was set to 1. D) Western blot analysis of HMCES protein levels in eGFP^+^-sorted *Rosa26^dCas^*^9^*^-SunTag^* B cells following 24 h of anti-CD180 treatment, viral transduction, and subsequent stimulation with LPS, TGFβ, and BAFF for 42 h. Data are representative of two independent experiments. The asterisk (*) indicates a non-specific band on the same blot used as a loading control. E) Top: Representative flow cytometry plots measuring the percentage of IgG1^+^ cells among eGFP^+^-gated *Rosa26^dCas^*^9^*^-SunTag^* B cells following LI stimulation and viral transduction. Bottom: Graph summarising the percentage of IgG1+ cells normalised to the mean of the two corresponding gRandom controls within each biological replicate, which was set to 100% (n = five mice in total over two independent experiments). F) Left: Representative flow cytometry plots showing the percentage of IgG1^+^ cells among GFP^+^-gated *WT* B cells following LI stimulation and viral transduction with empty vector (EV) or constructs expressing WT, C2A, or C2S HMCES proteins. Right, top: Graph summarising the percentage of IgG1^+^ cells normalised to the average of the EV controls for each experiment, which was set to 100% (n = four viral transductions across two independent experiments). Right, bottom: Western blot analysis of HMCES expression in unsorted B cells from the same cultures. Data are representative of four biological replicates analysed over two independent experiments. The upper and lower arrows indicate 2xHA-tagged and untagged virally expressed HMCES, respectively, whereas the asterisk (*) indicates a non-specific band on the same blot used as a loading control. G) Differentiation state-specific *Hmces* expression during the *in vivo* B cell response to immunization. Top left: Single-cell RNA-seq (scRNA-seq) analysis of antigen-specific B1-8hi B cells recovered five days after NP-KLH immunization.^99^ Top right: Pseudobulk *Hmces* expression (log2CPM) across Naïve, Pre-GC, and Early-GC B cell states (n = 3 mice). Each line and symbol represents one mouse (m1, m2, and m3). Statistical significance was assessed using an edgeR quasi-likelihood model with mouse identity as a blocking factor (Pre-GC *vs* Naïve, adjusted *P* = 5.48 x 10^-12^; Early-GC *vs* Pre-GC, adjusted *P* = 7.86 x 10^-24^). Bottom left: UMAP showing the distribution of the three B cell states using the original dataset coordinates. Bottom right: UMAP showing normalized *Hmces* expression in the same cells. Statistical significance in panels C, E, and F was assessed using two-sided Mann-Whitney U tests with data presented as mean ± SD. Only significant differences are indicated in panels C and E, whereas panel F shows comparisons with the empty vector (EV) control only. ns: not significant; *: P < 0.05; **: P < 0.01.

Previous studies identified HMCES as a contributor to A-EJ during CSR and showed that its deficiency impairs class switching.^97^ Together with our observation of pronounced early *Hmces* downregulation, these findings raised the possibility that CSR depends on the dynamic regulation of HMCES levels. We therefore asked whether sustained HMCES expression in activated B cells would affect CSR. To this end, we employed a dCas9–SunTag-based CRISPR activation (CRISPRa) platform that we previously optimized in primary B cells,^48^ enabling robust protein overexpression from endogenous loci (Fig. S6A). CRISPRa-mediated activation of *Hmces* markedly increased HMCES abundance at both the transcript and protein levels (Fig. 6, C and D, and S6B) and substantially reduced CSR to all tested isotypes (IgG1, IgG2b, IgA and IgG3) across different stimulation conditions (Fig. 6E and S6, B and C).

*Hmces* overexpression did not detectably affect cell division, *Aicda* expression, or *Ig* germline transcription (Fig. S6, D and E). These findings indicate that the observed CSR defect cannot be attributed to HMCES-mediated regulation of these processes and raise the possibility that HMCES directly influences the CSR reaction. Notably, HMCES was more recently shown to protect *Ig* variable regions from deletions during SHM, a function that requires its ability to form covalent crosslinks with abasic sites.^98^ This protective activity is thought to limit cleavage of abasic sites during the processing of AID-induced lesions,^98^ whereas efficient CSR requires the generation of DSBs at *Ig* switch regions.^30^ We therefore hypothesized that sustained HMCES expression might impair CSR by limiting DNA break formation. To test this hypothesis, we took advantage of the pronounced downregulation of endogenous HMCES upon B cell activation to assess the consequences of expressing wild-type (WT) or crosslinking-deficient HMCES on CSR. We employed two orthogonal mutants, HMCES^C2A^ and HMCES^C2S^, in which substitution of the N-terminal catalytic cysteine abolishes covalent crosslink formation at abasic sites (Fig. 6F).^91,93,95,96^ Enforced expression of WT HMCES markedly reduced CSR, consistent with our CRISPRa results (Fig. 6E and S6, B and C). In contrast, expression of either HMCES^C2A^ or HMCES^C2S^ failed to impair switching, despite comparable protein abundance (Fig. 6F). These findings demonstrate that the inhibitory activity of HMCES on CSR requires its DNA-crosslinking function, consistent with a role in limiting DNA break formation during CSR.

Interestingly, Shukla et al. (2020,^97^) also reported elevated *Hmces* expression in GC B cells, contrasting with the pronounced early downregulation we observed upon B cell activation. To determine whether these findings reflect distinct stages of the physiological B cell response, we examined *Hmces* expression *in vivo* by taking advantage of an adoptive-transfer immunization model. In this system, naïve, antigen-specific B1-8^hi^ B cells were transferred into recipient mice, followed by immunization with 4-hydroxy-3-nitrophenylacetyl-keyhole limpet hemocyanin (NP-KLH), allowing antigen-responsive B cells to be tracked through the early stages of the response.^99^ Single-cell RNA sequencing (scRNA-seq) at day 5 enabled us to distinguish naïve, pre-GC, and early-GC populations (Fig. 6G). We found that *Hmces* expression decreased sharply in pre-GC B cells but increased markedly upon entry into the early-GC state, a pattern consistently observed across all three mice. Thus, the *in vivo* findings reconcile the early repression observed in our *ex vivo* system with the elevated *Hmces* expression previously reported in GC B cells, demonstrating that HMCES expression is dynamically regulated across distinct stages of the B cell response.

Together, these findings identify HMCES as a functionally relevant target of activation-induced DNA repair remodeling and link its downregulation to efficient CSR. They further demonstrate that the regulation of DNA repair factors during B cell activation is not simply directed towards increasing repair capacity, but involves selective changes in individual repair activities with functional consequences for antibody diversification.

### Remodeling of the DNA repair program is a conserved hallmark of B cell activation

The analyses of mouse B cell activation revealed widespread transcriptional induction of DNA repair genes across pathways (Fig. 1F and S2G), temporally distinct responses (Fig. 3, B and C, and Fig. 4, B and C), and selective early and persistent repression of individual factors (Fig. 5, A and C). To investigate whether these features of DNA repair remodeling are conserved in humans, we analyzed two independent RNA-seq datasets of human peripheral blood B cells stimulated with CD40 ligand (CD40L) and IL-4 (Fig. 7A;^100,101^). The datasets offered complementary temporal information, with *Aguiar et al.* examining responses at 4, 24, 48, and 72 h relative to freshly isolated B cells, and *Guo et al.* independently assessing transcriptional changes at 24 h relative to time-matched unstimulated controls.

**Figure 7.**
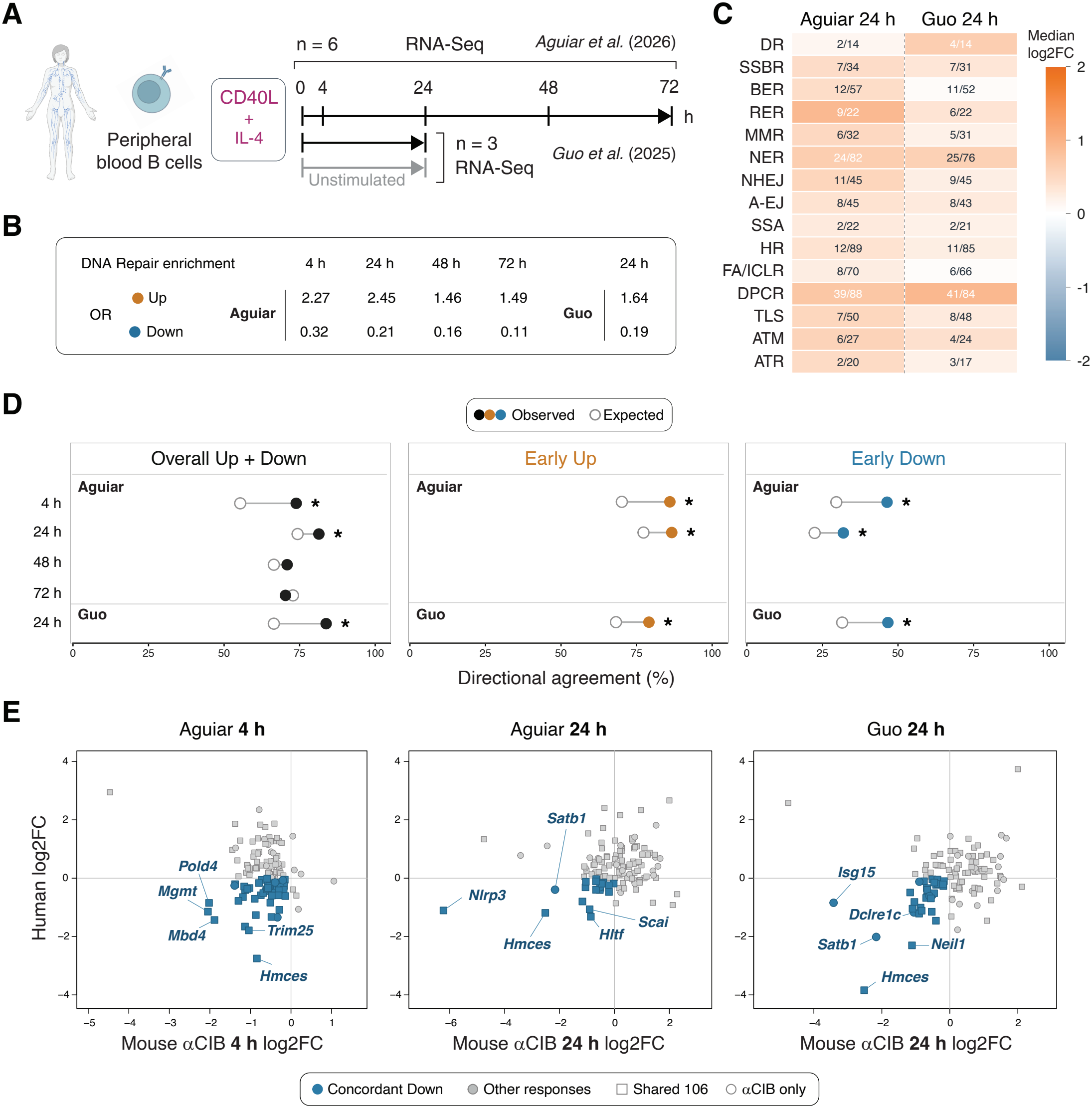
Activation-induced transcriptional remodeling of DNA repair genes is conserved in human B cells. A) Experimental designs of the published human peripheral blood B cell activation RNA-seq datasets from *Aguiar et al.* (2026)^101^ and *Guo et al.* (2025).^100^ B cells were stimulated with CD40L and IL-4. *Aguiar et al.* analyzed six donors at 0, 4, 24, 48, and 72 h relative to freshly isolated cells, whereas *Guo et al.* analyzed three donors at 24 h relative to time-matched unstimulated controls. B) Enrichment or depletion of upregulated and downregulated DNA Repair Universe genes relative to the remaining evaluable human transcriptome following B cell activation, expressed as odds ratios (ORs). Significantly upregulated and downregulated genes were defined by an adjusted *P* value < 0.05 and log2FC ≥ 1 or ≤ −1, respectively. For upregulation, the 95% confidence intervals were 1.78-2.86, 1.92-3.11, 1.01-2.07, and 1.08-2.01 (adjusted *P* = 2.24 x 10^-10^, 2.32 x 10^-11^, 0.0323, and 0.0146) for the Aguiar dataset at 4, 24, 48, and 72 h, respectively, and 1.28-2.09 (adjusted *P* = 1.41 x 10^-4^) for the Guo dataset at 24 h. For downregulation, the corresponding 95% confidence intervals were 0.17-0.56, 0.078-0.47, 0.019-0.58, and 0.013-0.40 (adjusted *P* = 6.46 x 10^-6^, 4.94 x 10^-6^, 0.00114, and 9.00 x 10^-6^) for Aguiar, and 0.11-0.31 (adjusted *P* = 1.56 x 10^-16^) for Guo. C) Transcriptional regulation of the 15 DNA Repair Universe categories at 24 h following human B cell activation in the Aguiar and Guo datasets. Heatmap colors and numerical annotations are defined as in Fig. 1F. D) Directional conservation of mouse DNA repair transcriptional responses in human B cells. Left: Overall directional conservation using time-specific subsets of 217 mouse DNA repair genes significantly regulated in the same direction under both LPS and IL-4 (LI) and anti-CD40, IL-4, and BAFF (αCIB) stimulation at one or more corresponding time points (black). Middle: Directional conservation of 166 genes significantly upregulated at 4 and/or 8 h under both mouse stimulation conditions (orange). Right: Directional conservation of 106 genes significantly downregulated at 4 and/or 8 h under both conditions (blue). Filled circles indicate the observed percentage of genes showing the same direction of regulation in mouse and human, whereas open grey circles indicate the expected agreement based on gene-label permutation (overall Up and Down) or the background frequency of positive or negative log2FC values among evaluable human DNA repair genes (early-Up and early-Down populations). Statistical significance was assessed using gene-label permutation tests (left) or one-sided hypergeometric tests (middle and right). Asterisks indicate significant excess directional agreement (adjusted *P* < 0.05, or unadjusted *P* < 0.05 for the single Guo overall comparison). E) Gene-level comparison of transcriptional responses for the 130 DNA Repair Universe genes significantly downregulated at 4 and/or 8 h following mouse αCIB stimulation, including 106 also downregulated early following LI stimulation. Blue and grey symbols indicate concordant negative log2FC values and other responses, respectively, while squares and circles distinguish genes shared between the LI and αCIB early-Down populations from those specific to αCIB. Selected gene labels identify up to five genes with concordant negative log2FC values per comparison, ranked by the sum of their mouse and human log2FC values.

We first examined the regulation of DNA repair genes relative to the remaining transcriptome during human B cell activation. In both datasets, DNA Repair Universe genes were significantly enriched among upregulated genes and depleted among downregulated genes at all analyzed time points (Fig. 7B and Table S10), recapitulating the preferential induction and relative protection from downregulation observed in mouse B cells. In addition, at 24 h, all 15 DNA Repair Universe categories showed positive median log2FC values in both human datasets, consistent with the later mouse responses (Fig. 7C and Table S10).

We next examined the conservation of transcriptional regulation at the individual-gene level. To this end, we assessed whether genes significantly regulated in the same direction under both mouse stimulation conditions exhibited corresponding changes in their human orthologues more frequently than expected by chance, accounting for the background distribution of transcriptional responses in human DNA repair genes (Fig. 7D and Table S10). Directional agreement was significantly enriched at 4 and 24 h in the Aguiar dataset and at 24 h in the Guo dataset. This enrichment was also observed when early-upregulated and early-downregulated mouse genes were analyzed separately, demonstrating that directional conservation encompasses both induction and repression (Fig. 7D and Table S10).

To identify specific DNA repair factors illustrating the conserved early repression, we compared the expression changes of genes downregulated early following mouse αCIB stimulation, which more closely resembles the human CD40L and IL-4 activation conditions, with their human orthologues. This analysis identified a substantial subset of early-repressed mouse DNA repair factors showing concordant negative transcriptional responses in human B cells, with the highest agreement observed at 4 h (40%), consistent with the conservation of early repression (Fig. 7E and Table S10). Notably, *Hmces* was consistently downregulated in all three mouse-human comparisons (Fig. 7E), demonstrating conservation of its transcriptional repression in human B cells and extending the biological relevance of its role in antibody diversification (Fig. 5C and 6).

Together, these findings establish activation-induced remodeling of the DNA repair program as a conserved hallmark of B cell activation, revealing a coordinated yet selective transcriptional response that encompasses both widespread induction and repression of functionally relevant DNA repair factors.

## Discussion

DNA repair is essential for maintaining genome integrity, yet how cells reconfigure the expression of their DNA repair machinery as part of physiological programs remains largely unexplored. Understanding this regulation is essential to determine how state transitions, endogenous signaling cues, and changes in the cellular environment shape DNA repair remodeling, and whether such changes influence genome maintenance and specialized cellular functions. B cell activation provides a particularly informative model to address these questions, as defined physiological signals drive initially quiescent, mature B cells through cellular growth, proliferation, and differentiation, while requiring them to preserve genome integrity alongside the programmed DNA modifications essential for antibody diversification. Our *ex vivo* activation system allows us to resolve the immediate and progressive transcriptional response, rather than examining established differentiation states already shaped by proliferation and selection.

By integrating time-resolved transcriptomic and quantitative proteomic analyses with a comprehensive, mechanistically curated repertoire of mammalian DNA repair factors, we uncover a conserved, temporally organized and selective program of DNA repair remodeling during B cell activation. At the transcriptional level, this response unfolds in two distinct phases. The early remodeling occurs in activated B cells before their first S phase and is characterized by preservation of DNA repair gene expression against widespread transcriptional downregulation. This initial response is followed by a second phase that emerges as B cells begin to enter S phase and is marked by broad preferential induction of DNA repair genes. This widespread induction places previous observations of increased expression of selected DNA repair factors in GC B cells and following T cell-mediated B cell activation within a broader biological context.^45–47^ Importantly, the broad transcriptional response is largely preserved in AID-deficient B cells, consistent with previous observations for specific DNA repair factors.^46^ Together, these findings indicate that the transcriptional regulation of DNA repair is an integral component of the biological program initiated by B cell activation rather than arising purely in response to replication-associated or programmed DNA damage.

The preferential induction of DNA repair genes extends across all DNA repair pathways and associated signaling processes. Increased expression of repair factors with established functions in DNA replication is consistent with the transcriptional program associated with exit from quiescence and progression toward proliferation.^13,19,21^ However, transcriptional remodeling extends well beyond replication-associated functions. Understanding the biological significance of this response requires consideration of the broader molecular organization of DNA repair. Many repair factors contribute to multiple pathways, inherently linking their transcriptional responses, while others perform additional functions outside DNA repair. The induction of proteasome subunits contributing to DPC repair exemplifies how the availability of machinery serving broader cellular requirements may also influence DNA repair capacity.^78^ By explicitly capturing this molecular complexity, including both direct repair components and their regulators, the DNA Repair Universe provides an evolving framework for investigating how DNA repair capacity is regulated within the broader context of cellular physiology.

Despite the early protection from downregulation, individual DNA repair factors undergo pronounced repression that occurs rapidly upon activation and can persist into the later phase. HMCES exemplifies the biological significance of this selective regulation. By protecting abasic sites from cleavage, HMCES performs a genome-protective function that can be counterproductive during CSR, where DSB formation is essential for antibody diversification. Our finding that sustained HMCES expression inhibits CSR in a crosslinking-dependent manner supports a model in which its transcriptional repression facilitates the conversion of AID-induced lesions into DSBs. This model does not preclude the previously described crosslinking-independent contribution of HMCES to A-EJ during CSR.^97^ Rather, these two molecular activities may coexist, acting at distinct stages of CSR: protection of abasic intermediates prior to DSB formation and promotion of end joining thereafter. The net inhibitory effect of sustained HMCES expression suggests that its crosslinking-dependent activity outweighs its positive contribution to end joining by limiting the availability of recombinogenic DSBs.

The dynamic regulation of HMCES during the physiological B cell response provides a framework for reconciling its seemingly opposing functions during CSR and SHM. The repression of HMCES observed during early activation *ex vivo* is recapitulated in pre-GC B cells *in vivo*, whereas its expression increases upon GC entry. This temporal pattern is particularly relevant given that the same DNA-crosslinking activity that interferes with CSR protects *Ig* variable regions against deletions during SHM.^98^ Moreover, it aligns with the revised view of the temporal organization of antibody diversification, whereby CSR occurs predominantly before GC formation and declines as SHM commences.^102^ We therefore propose that early HMCES repression facilitates CSR-associated DSB formation in pre-GC B cells, whereas its subsequent re-expression favors the preservation of *Ig* gene integrity during SHM in the GC reaction (Fig. 8). Our findings thus establish the early phase of DNA repair transcriptional remodeling not merely as a prelude to widespread induction, but as a window of regulation with functional consequences for the ensuing B cell response. More broadly, they suggest that DNA repair remodeling is not simply directed toward increasing repair factor abundance, but instead reflects the selective modulation of DNA repair machineries according to the changing biological demands of activated B cells.

**Figure 8.**
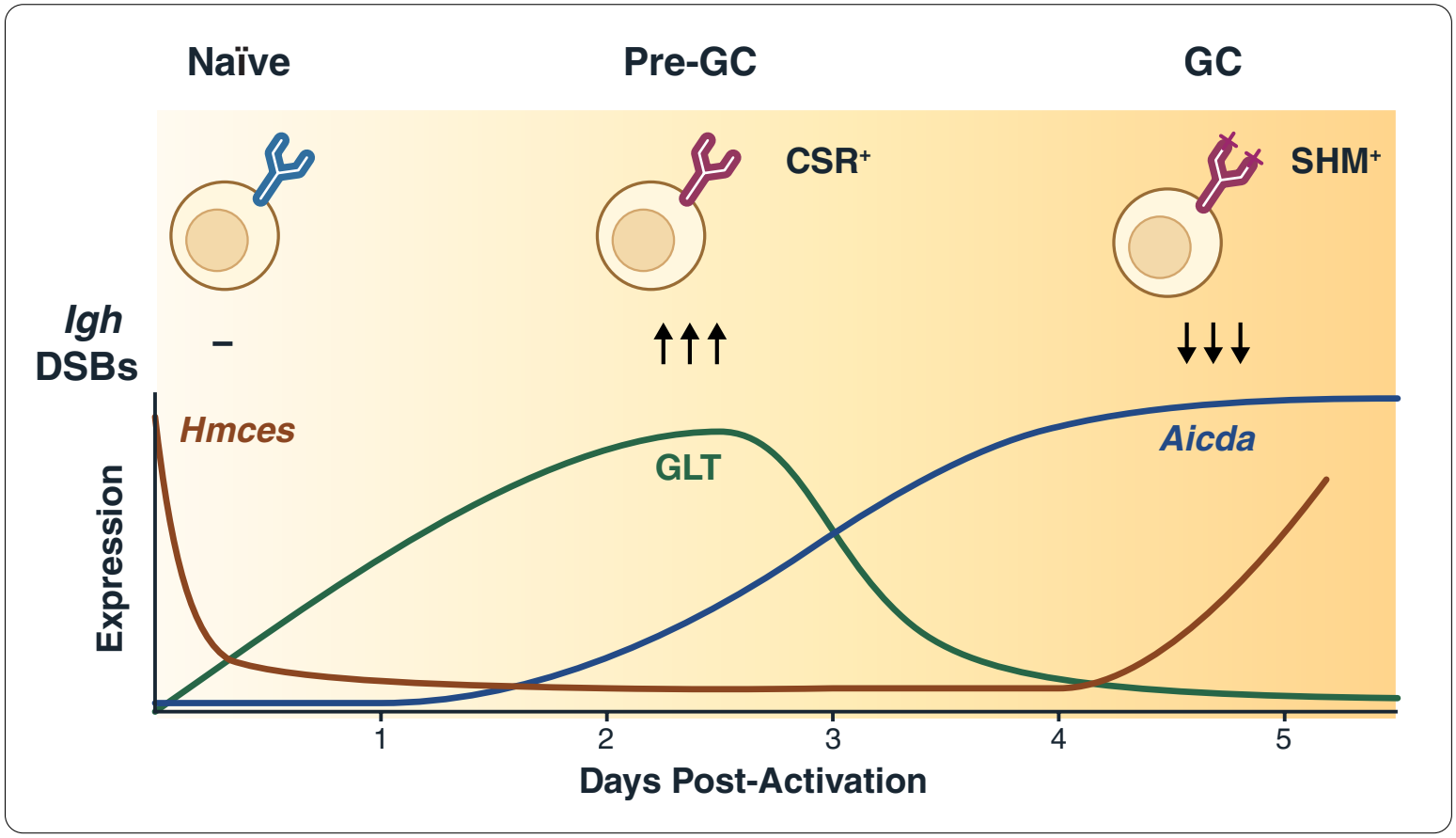
Dynamic regulation of HMCES expression promotes efficient antibody diversification during immune responses. Schematic representation of the temporal regulation of *Hmces*, *Aicda*, and *Ig* germline transcripts (GLTs) in relation to DSB formation at the *Igh* locus during the transition from activated B cells through the pre-GC stage to GC B cells.

HMCES represents one of numerous dynamically regulated DNA repair factors identified in our study whose expression patterns may have important implications for B cell biology and cellular physiology. The integration of transcriptomic and proteomic data provides a further basis for prioritizing candidates for functional investigation. The genetic tractability of the mouse B cell system enables us to dissect the mechanisms governing their regulation and establish their functional significance, while the conservation of DNA repair remodeling in human B cells encourages investigation of its broader biological relevance. A key question is how the distinct phases of DNA repair remodeling are mechanistically linked to the transcriptional programs governing exit from quiescence and subsequent cell-cycle progression. An important next step will be to determine which features of this transcriptional program are shared across cell types and physiological transitions, and which reflect specialized cellular requirements. A further challenge will be to establish how endogenous signaling cues, age, biological sex, and changes in the cellular environment influence the nature and dynamics of this response. Within the B cell lineage, whether the remodeled DNA repair landscape is reset or retained in memory B cells, and how this influences their response to subsequent activation, represents a particularly interesting question.

Ultimately, understanding the physiological regulation of DNA repair requires establishing how changes in transcript and protein abundance translate into changes in repair capacity, activity, and fidelity. In B cells, this offers an opportunity to investigate how the regulation of individual repair activities enables the coexistence of faithful genome maintenance and the mutagenic processes required for antibody diversification. More broadly, our study opens a new avenue for investigating how the regulation of DNA repair is integrated into physiological programs and how this regulation shapes cellular function and genome integrity.

## Materials and Methods

### Mice, B cell isolation and culture

*Aicda*^-/-^ and *Rosa26^dCas^*^9^*^-SunTag^* mice were generated as previously described^48,103^. Homozygous and heterozygous *Rosa26^dCas^*^9^*^-SunTag^* mice were used interchangeably, as both genotypes supported comparable levels of target gene overexpression. Mice were maintained under specific pathogen-free (SPF) conditions at 20 ± 2°C and 55 ± 15% relative humidity, with a 12 h light/dark cycle. All animal experiments were conducted in accordance with protocols approved by the Landesamt für Gesundheit und Soziales (LAGeSo, Berlin, Germany) and in compliance with European Union Directive 2010/63/EU. Mice of both sexes, aged 8–18 weeks, were used, with age-matched mice within each experiment.

Resting splenic B cells were isolated using anti-CD43 MicroBeads (Miltenyi Biotec) and cultured in RPMI 1640 medium (Life Technologies) supplemented with 10% fetal bovine serum (FBS; Sigma-Aldrich), 10 mM HEPES, 1 mM sodium pyruvate, 1x Antibiotic-Antimycotic, 2 mM L-glutamine, and 55 μM 2-mercaptoethanol (all from Life Technologies), at 37°C and 5% CO₂. Primary B cells were stimulated for up to 96 h with the following combinations, as indicated: 25 μg/mL LPS (Sigma-Aldrich) and 5 ng/mL mouse IL-4 (Miltenyi Biotec) (LI); 25 μg/mL LPS, 100 ng/mL BAFF (PeproTech), and 2 ng/mL mouse TGFβ (R&D Systems); 25 μg/mL LPS, 100 ng/mL BAFF, 2 ng/mL TGFβ, and 5 ng/mL mouse IL-5 (PeproTech); 5-25 μg/mL LPS alone; or 500 ng/mL anti-mouse CD40 (BioLegend), 5 ng/mL IL-4, and 100 ng/mL BAFF (αCIB).

### RNA sequencing

RNA was extracted using TRIzol (Invitrogen) according to the manufacturer’s instructions, and residual genomic DNA was removed using TURBO DNase (Invitrogen). Ribosomal RNA (rRNA) was depleted using the Ribo-Zero Gold rRNA Removal Kit (Illumina), except for the LPS-based activation RNA-seq datasets presented in Fig. 1, Fig. S1 and Fig. S2E, for which a pool of 195 50-base DNA oligonucleotides complementary to the full length of each rRNA was used, followed by RNase H (Epicentre) treatment^104^. Libraries were prepared using the TruSeq Stranded Total RNA Library Prep Kit Gold (Illumina) according to the manufacturer’s instructions. Sequencing was performed on Illumina NovaSeq platforms. The LPS-only dataset was generated using 100-nt single-end reads (NovaSeq 6000 SP), the late LI and LPS, BAFF, and TGFβ datasets using 150-nt paired-end reads (NovaSeq 6000 S4), and the early LI dataset using 150-nt paired-end reads (NovaSeq X Plus 10B). The αCIB and *Aicda*^-/-^ datasets were generated using 150-nt paired-end reads (NovaSeq X Plus 10B). All RNA-seq experiments were performed with three biological replicates.

### Construction and mechanistic curation of the DNA Repair Universe

The DNA Repair Universe was established by integrating a database-derived gene collection with an independent, pathway-specific literature curation. The initial collection was assembled from the MSigDB Reactome DNA Repair (REACTOME_DNA_REPAIR, MSigDB v2026.1.Mm, Reactome v95) and Gene Ontology Biological Process DNA Repair gene sets (GOBP_DNA_REPAIR, MSigDB v2026.1.Mm, GO release 2025-10-10), with additional factors incorporated from selected KEGG DNA repair pathway annotations (KEGG release 119.0, July 2026). Independently of these database-derived annotations, each pathway was reconstructed through a systematic evaluation of the mechanistic literature. The two sources were subsequently reconciled bidirectionally to improve both the comprehensiveness and mechanistic specificity of the final collection, allowing the inclusion of additional experimentally supported factors and pathway assignments while excluding insufficiently supported memberships from the final analysis set. The curation encompassed 12 DNA repair pathways, TLS as a distinct DNA damage-tolerance mechanism, and ATM- and ATR-dependent repair signaling. For each category, literature searches independently addressed general DNA repair mechanisms and relevant B cell physiological processes, including SHM, CSR, and V(D)J recombination.

Literature searches combined authoritative mechanistic reviews, independent searches of recent primary studies covering at least the preceding five years, and definitive historical publications without a lower date cutoff. Coverage was further assessed by examining the work of established research groups in DNA repair and, where relevant, B cell biology. Individual gene-pathway assignments were evaluated on the basis of published mechanistic evidence and the predefined functional criteria described below. The complete list of publications used for the mechanistic curation of the DNA Repair Universe is provided in the Supplementary Reference List.

Each gene-pathway assignment was evaluated according to two fundamental criteria: (1) productive pathway membership, requiring experimental evidence that the factor contributes to the progression, processing, completion, efficiency, or fidelity of a *bona fide* repair or lesion-bypass reaction; and (2) reaction integration, determining whether the factor participates directly in the active repair or lesion-bypass reaction or supports it through regulatory or accessory mechanisms.

For the 12 DNA repair pathways and TLS, PRIMARY classification required three conditions: (i) an experimentally established molecular function within the active repair or lesion-bypass reaction, either individually or through a compositionally defined functional complex; (ii) experimental evidence causally linking this function to productive operation of the corresponding pathway; and (iii) specific experimental attribution to the assigned repair pathway, including an established mechanistic branch where applicable, distinguishing its contribution from potentially overlapping or competing repair mechanisms. Qualifying functions included catalytic and noncatalytic contributions to substrate recognition and processing, synapsis, annealing, repair synthesis, ligation, and other reaction-integrated activities. For multiprotein complexes, evidence obtained at the level of the intact complex was considered sufficient when its pathway-specific reaction function and the functional participation of the individual subunit were experimentally established.

Factors with demonstrated productive contributions to the pathway that did not satisfy the requirements for PRIMARY classification were assigned to SECONDARY. These included proteins involved in repair-specific recruitment, signaling, chromatin regulation, end protection, and other regulatory or accessory processes. Factors lacking sufficient evidence of productive pathway involvement were excluded from the corresponding pathway assignment, including those supported only by pathway inhibition, competition with another repair mechanism, physical association, or general DNA damage responses. Importantly, exclusion from one pathway did not preclude inclusion in another when independently supported.

Mammalian mechanistic evidence was prioritized. Evidence from human and other mammalian systems was considered applicable to mouse genes where orthology and conservation of the relevant molecular function were supported. For RER and DPCR, two repair pathways whose molecular mechanisms have been characterized in detail more recently, a limited number of factors supported by pathway-specific mechanistic evidence from nonmammalian systems were also included to avoid underrepresenting their repair machinery, with the corresponding evidence limitations explicitly annotated.

ATM- and ATR-dependent signaling were curated separately, restricting membership to signaling components or defined functional modules with experimentally supported DNA repair-directed activities. ATM/ATR-dependent phosphorylation or physical association alone was insufficient to establish membership without evidence of a functional contribution to repair-directed signaling. Checkpoint-only, cell fate, and general stress responses were excluded, and signaling assignments were not subdivided into primary and secondary classes. B cell-specific repair functions were eligible under the same mechanistic criteria as those established in other mammalian systems, whereas participation in antibody diversification or initiation of DNA lesions alone did not establish repair-pathway membership.

Each gene-category assignment was evaluated independently, permitting multiple pathway memberships when supported by distinct experimental evidence. Gene symbols were standardized to mouse nomenclature, and Ensembl gene identifiers were verified. For analyses encompassing the complete DNA Repair Universe, genes were counted only once, while all independently supported gene-category assignments were retained for pathway-level analyses. The complete set of curated gene-category assignments, mechanistic classifications, and evidence-exception annotations is provided in Table S3.

### Quantitative proteomics

#### Sample preparation

Primary B cells were isolated from the spleens of three wild-type (C57BL/6) and three *Aicda*^-/-^ mice and analyzed either resting (0 h) or after *ex vivo* activation for 48, 72 or 96 h after cytokine stimulation. Cell pellets (7.5 x 10^6^ to 4.6 x 10^7^ cells) were lysed in a buffer containing 1 % (w/v) sodium deoxycholate (SDC), 150 mM NaCl, 100 mM Tris-HCl (pH 8.5), 10 mM dithiothreitol (DTT) and 40 mM chloroacetamide (CAA), and incubated for 10 min at 95 °C to denature proteins and to reduce and alkylate cysteines in a single step. After cooling to room temperature, 25 U of benzonase nuclease (Merck Millipore) were added and samples were incubated for 30 min at room temperature to degrade nucleic acids. Proteins were digested overnight at 37 °C with trypsin (Promega) and Lys-C (Wako) at an enzyme-to-protein ratio of 1:50. Digestion was quenched by acidification with formic acid to a final concentration of 1 % (v/v), and peptides were desalted on an Agilent Bravo AssayMAP platform (Agilent Technologies). Peptide concentrations were determined via BCA assay and samples were adjusted to 0.5 µg/µL in 0.1 % formic acid / 3 % acetonitrile before analysis.

#### LC-MS/MS

Peptides were separated on a Vanquish Neo UHPLC system coupled online to an Orbitrap Exploris 480 mass spectrometer (both Thermo Fisher Scientific), using a 20 cm in-house packed analytical column (1.9 µm particle size, Dr. Maisch) at a flow rate of 250 nL/min. Solvent A was 0.1 % formic acid and 3 % acetonitrile, and solvent B was 0.1 % formic acid in 90 % acetonitrile. Peptides were eluted with a 106 min gradient: 2 % to 4 % B in 1 min, to 20 % B at 68 min, to 30 % B at 88 min and to 60 % B at 98 min, followed by a column wash with 90 % B (reached at 99 min and held for 5 min) and a return to 0 % B within 2 min. A total of 1 µg of peptides was injected per sample. Data were acquired in data-independent acquisition (DIA) mode using staggered 12 m/z isolation windows with stepped normalised collision energy (NCE 26, 29, 32). Full MS (MS1) scans were acquired over an m/z range of 350–1650 at a resolution of 120,000, and MS/MS (MS2) scans were acquired at a resolution of 30,000. The 24 samples were acquired on 19 April 2024.

### Cell cycle and proliferation analysis

To assess cell cycle progression in activated B cells, cultures were pulsed with 5-Bromo-2′-deoxyuridine (BrdU, final concentration, 10 µM) for 35 min before collection at the indicated time points. Subsequent staining steps were performed according to the manufacturer’s instructions (APC BrdU Kit, 552598, BD Pharmingen). Samples were acquired on an LSRFortessa cell analyzer (BD Biosciences), and cell cycle phase distributions were determined based on BrdU incorporation (logarithmic scale) and DNA content (7-aminoactinomycin D, 7-AAD, linear scale).

B cell division was assessed by CellTrace Violet (Thermo Fisher Scientific) dilution. B cells were stained with 2 µM CellTrace Violet in prewarmed PBS for 20 min at 37°C in the dark, washed once with prewarmed RPMI medium, and seeded for culture. At the indicated time points, cells were harvested and analyzed using an LSRFortessa cell analyzer (BD Biosciences). The number of cell divisions was determined based on successive peaks of CellTrace Violet fluorescence dilution.

### Viral transduction, CRISPRa and ectopic protein expression

The retroviral pMSCV-gRNA-scFv-VP64-eGFP vector was previously generated in our laboratory.^48^ Guide RNAs (gRNAs) targeting the promoter region of *Hmces* (g*Hmces*) and non-targeting controls (gRandom) were designed using the Weissman CRISPR tool^105^ and cloned into the pMSCV vector. The following oligonucleotide sequences (5′–3′) were used: gRandom-1, CACCGGCTTTCACGGAGGTTCGACG; gRandom-2, CACCGATGTTGCAGTTCGGCTCGAT^105^; gHmces-1, CACCGGGACCTGAGACAGGCACCCC; gHmces-2, CACCGGGGGGACCCTGAGGCCTCCT; and gHmces-3, CACCGGGGCGGAAGAGAGGACCCGG. Individual gRNA-expressing constructs were co-transfected with the pCL-Eco packaging plasmid into BOSC23 cells using FuGENE HD Transfection Reagent (Promega). BOSC23 cells were cultured in DMEM (Life Technologies) supplemented with 10% FBS, 1x penicillin-streptomycin (Life Technologies), and 2 mM L-glutamine (Life Technologies) at 37°C and 5% CO₂. For CSR analysis, naïve B cells isolated from *Rosa26^dCas^*^9^*^-SunTag^* mice were cultured under the stimulation conditions described above and transduced with viral supernatants collected from transfected BOSC23 cells 24 h after isolation and activation. For reverse transcription quantitative PCR (RT-qPCR) and Western blot analyses, naïve B cells were initially cultured for 24 h with 0.5 µg/mL anti-CD180 (BD Biosciences). Following retroviral transduction, the indicated stimulation cocktails were added to the cultures to allow HMCES overexpression before the induction of CSR-associated DNA breaks. eGFP^+^ cells were sorted 42 h after stimulation for subsequent analysis.

For ectopic HMCES expression, WT HMCES and the crosslinking-deficient mutants HMCES^C2A^ and HMCES^C2S^ were cloned into the pMX-235 retroviral vector.^91,93,95,96^ Individual constructs were co-transfected with the pCL-Eco packaging plasmid into BOSC23 cells as described above. Primary B cells were seeded at a density of 5 x 10⁵ cells/mL, stimulated with LI, and transduced with viral supernatants on two consecutive days following isolation. Cells were collected 72 h after activation for Western blot analysis and 96 h after activation for CSR assessment.

### Flow cytometry and class switch recombination analysis

Cells were stained for 20 min on ice with the following antibodies: anti-IgG1-APC (BD Pharmingen, 560089, clone A85-1, 1:400), anti-IgA-PE (SouthernBiotech, 1040-09, 1:100), anti-IgG3-biotin (BD Biosciences, 553401, clone R40-82, 1:200) followed by streptavidin-APC (BD Biosciences, 554067, 1:400), or anti-IgG2b-PE (BioLegend, 406708, clone RMG2b-1, 1:400). Samples were acquired on an LSRFortessa cell analyzer (BD Biosciences) and analysed with FlowJo (v10.10).

### Western blot

Stimulated B cells were collected and lysed in RIPA buffer (Sigma-Aldrich) supplemented with 1× cOmplete EDTA-free Protease Inhibitor Cocktail (Roche) and 1 mM DTT. Membranes were blocked with 5% skimmed milk in TBS-Tween® 20 and incubated with the following primary antibodies: anti-HMCES (Santa Cruz, sc-514238, 1:500), anti-AID (eBioscience, 14-5959-82, 1:250), and anti-tubulin (Abcam, ab4074, 1:10,000). For the *Aicda^−/−^* sample shown in Fig. 6B, B cells were initially cultured for 20 h with 0.5 µg/mL anti-CD180 (BD Biosciences) before cytokine stimulation.

### RT-qPCR

Total RNA was extracted from sorted eGFP^+^ cells using TRIzol Reagent (Invitrogen). Genomic DNA was removed using the RapidOut DNA Removal Kit (Thermo Fisher Scientific), and RNA was reverse-transcribed using the iScript cDNA Synthesis Kit (Bio-Rad) according to the manufacturer’s instructions. The resulting cDNA was amplified using Luna Universal qPCR Master Mix (NEB) on a StepOnePlus Real-Time PCR System (Applied Biosystems). Transcript levels were normalized to *Ubc* expression. Relative expression levels were calculated using the mean of the two corresponding gRandom controls within each biological replicate, which was set to 1. The following forward and reverse primer sequences (5′–3′) were used, respectively: *Ubc*, GCCCAGTGTTACCACCAAGA and CCCATCACACCCAAGAACA^106^; *Hmces*, GGTGAACAATTCCCGAAACA and TCCTTTGACTGCTGCCATTT; *Aicda*, GAAAGTCACGCTGGAGACCG and TCTCATGCCGTCCCTTGG^107^; GLTμ, CTCTGGCCCTGCTTATTGTTG and GAAGACATTTGGGAAGGACTGACT; GLTγ1, GGCCCTTCCAGATCTTTGAG and GGATCCAGAGTTCCAGGTCACT; GLTα, CCTGGCTGTTCCCCTATGAA and GAGCTGGTGGGAGTGTCAGTG; GLTγ3, TGGGCAAGTGGATCTGAACA and CTCAGGGAAGTAGCCTTTGACA; and GLTγ2b, CACTGGGCCTTTCCAGAACTA and CACTGAGCTGCTCATAGTGTAGAGTC.^103^

### Data analysis and statistical methods

#### RNA-seq processing and differential-expression analysis

First, RNA-seq reads were processed with *fastp* (version 0.23.2;^108^) to trim the adapter sequence. Thereafter, reads were aligned with STAR (Version 2.7.3a;^109^) to the mouse reference genome (GRCm38) using Gencode M12 gtf annotation file, and gene-level read counts were obtained using *featureCounts* (SUBREAD v2.0.6;^110^). Genes lacking valid log2FC or adjusted *P* values were excluded from the corresponding downstream analyses. Normalization and differential-expression analysis were performed using DESeq2 (version 1.38.0;^111^). All RNA-seq experiments included three biological replicates per experimental condition. For independently generated RNA-seq datasets, differential-expression analysis was performed using experimental group as the design factor (∼ group). For the combined early and late LI activation time courses, experimental batch was included in the design (∼ group + batch). Differential expression was assessed at each activation time point relative to resting B cells (0 h). Direct comparisons between stimulation conditions were performed where indicated. Genes were classified as significantly upregulated or downregulated based on an adjusted *P* value ≤ 0.05 and a log2FC ≥ 1 or ≤ −1, respectively, unless otherwise indicated. Genes with insufficient expression were excluded: we retained genes with at least 5 reads in at least 3 samples. PCA was performed using variance-stabilizing transformed (VST) expression values. Gene identifiers were retained as Ensembl gene IDs, and gene symbols were reported where available from the corresponding annotation resources. Gene matching was based on Ensembl gene IDs, irrespective of gene symbol availability, except where explicitly stated. Unless otherwise indicated, computational analyses were performed using R (version 4.6.1) in RStudio (version 2026.09.0+174; Posit Software).

#### Functional-module enrichment analysis

Functional-module enrichment analysis was performed using the tmod R package (version 0.50.13;^112^) and immune coexpression modules (Fig. S1B;^55,112^) or MSigDB Hallmark gene sets (Fig. S5C; r-msigdbr package version 7.5.1;^113^). Genes were ranked according to *P* value for the CERNO-test analysis in Fig. S1B and absolute log2FC for the analysis in Fig. S5C. Enrichment was quantified using the area under the curve (AUC), and *P* values were adjusted for multiple testing using Benjamini-Hochberg method. For Fig. S1B, modules were retained for visualization based on an AUC ≥ 0.65 and an adjusted *P* value ≤ 0.05.

For the direct comparison between LI internal control and anti-CD40, IL-4, and BAFF stimulation at 48 h (Fig. S5C), five representative MSigDB Hallmark gene sets were selected from the significantly enriched signatures (FDR < 0.05) based on statistical significance, biological relevance, and limited gene-set redundancy. Redundancy was assessed by calculating pairwise Jaccard similarities using the complete gene-set memberships from the original MSigDB Hallmark collection employed in the enrichment analysis. Gene-set memberships were matched to the differential-expression results using Entrez gene identifiers. Where multiple Ensembl identifiers mapped to the same Entrez identifier, the entry with the highest mean normalized expression (baseMean) was retained, and sensitivity analyses confirmed that excluding ambiguous mappings did not alter the results. For each selected gene set, the proportions of evaluable genes significantly more highly expressed under either stimulation condition were calculated using an adjusted *P* value < 0.05 and log2FC ≥ 1 or ≤ −1, respectively, with the remaining evaluable genes assigned to a third category. The resulting proportions were used to characterize the direction and extent of differential gene expression within each Hallmark gene set, while the original tmod FDR values quantified enrichment based on absolute log2FC ranking.

#### Enrichment analysis of transcriptionally regulated DNA repair genes

Enrichment of transcriptionally regulated DNA repair genes relative to the remaining transcriptome was assessed following LI (Fig. 1D and 3B), LPS, BAFF and TGFβ (Fig. S2B), LPS-only (Fig. S2E), or anti-CD40, IL-4, and BAFF stimulation (Fig. 4B). The same analysis was performed for *Aicda^−/−^* B cells at 48 h following LI stimulation (Fig. 2A). The analysis used the final curated DNA Repair Universe (428 unique genes), with each gene counted once based on its Ensembl identifier, irrespective of multiple pathway memberships. Genes lacking valid log2FC or adjusted *P* values were excluded. At each time point, genes were classified as upregulated (adjusted *P* ≤ 0.05 and log2FC ≥ 1) or downregulated (adjusted *P* ≤ 0.05 and log2FC ≤ −1), relative to resting B cells (0 h). For each stimulation condition, time point, and direction of regulation, a 2 x 2 contingency table compared the number of genes meeting the corresponding criterion *versus* all other evaluable genes within the DNA Repair Universe and the remaining transcriptome, excluding DNA repair genes. Enrichment or depletion was assessed using two-sided Fisher’s exact tests in R (fisher.test), reporting ORs and 95% confidence intervals. *P* values were adjusted using the Benjamini–Hochberg procedure (p.adjust, method = "BH"), with adjusted *P* < 0.05 considered statistically significant. Correction was applied across 12 comparisons for the late LPS-based time courses (two stimulation conditions x three time points x two regulatory directions), eight comparisons for the early LPS and IL-4 time course (four time points x two regulatory directions), and two comparisons for the independent LPS-only dataset at 48 h (upregulation and downregulation). For the comparison of LI reference stimulation and αCIB stimulation (Fig. 4B), differential-expression results were obtained from the combined early and late LPS and IL-4 RNA-seq datasets presented in Fig. 3, analyzed using DESeq2 with activation time point and experimental batch included in the design (∼ group + batch), and from the independently generated anti-CD40, IL-4, and BAFF RNA-seq dataset, analyzed using experimental group as the design factor (∼ group), respectively. The same DNA repair gene enrichment procedure was applied to both datasets across six activation time points (4, 8, 24, 48, 72, and 96 h). Benjamini–Hochberg correction was performed separately for the LI reference dataset and the αCIB dataset, across 12 Fisher tests per condition (six time points x two regulatory directions). For the analysis of *Aicda^−/−^* B cells, Benjamini–Hochberg correction was applied across two comparisons. The complete contingency-table counts and corresponding statistical results are provided in Tables S1, S2, S4, S6, S7, and S8.

#### Pathway-level transcriptional analysis

To characterize pathway-level transcriptional regulation, we analyzed the 15 DNA Repair Universe categories at 48, 72, and 96 h following LPS and IL-4 or LPS, BAFF and TGFβ stimulation (Fig. 1F and S2G), and across the complete 4-96 h activation time courses following LI or αCIB stimulation (Fig. 5A and Table S9), relative to resting B cells. Genes were assigned to the 15 curated functional categories based on their experimentally supported memberships, allowing individual genes to contribute to multiple categories. Gene assignments were matched to RNA-seq data using Ensembl identifiers. For each category, condition, and time point, the median log2FC was calculated across all genes with valid log2FC values, irrespective of statistical significance or fold-change magnitude. In Fig. 1F and S2G, the number of significantly upregulated genes (adjusted *P* ≤ 0.05 and log2FC ≥ 1) was additionally calculated and indicated within each heatmap cell relative to the total number of measurable genes in the corresponding category. For Fig. 5A, LI gene-level log2FC distributions were visualized using violin plots, with pathway medians indicated by horizontal bars and color coding. Table S9 provides the pathway medians and numbers of evaluable, significantly upregulated, and significantly downregulated genes for both stimulation conditions, together with primary and secondary gene-pathway assignments showing concordant regulation at corresponding time points. Concordance was defined by positive or negative log2FC values in both conditions, irrespective of statistical significance or fold-change magnitude.

#### Temporal DNA repair gene expression analysis

Temporal expression dynamics of the curated DNA Repair Universe were analyzed using RNA-seq data from primary mouse B cells stimulated with LI or αCIB at 0, 4, 8, 24, 48, 72, and 96 h (Fig. 3C and 4C, respectively). Of the 428 genes comprising the curated DNA Repair Universe, 426 were represented in the RNA-seq datasets used for these analyses; Cux2 and Shld3 were absent from the analyzed expression datasets. The independently performed early and late RNA-seq experiments for the LI stimulation were jointly analyzed using DESeq2 with experimental batch included in the design (∼ group + batch). VST (blind = FALSE) was performed using the DESeq2 R package.^111^ For visualization, batch-associated effects were adjusted using the removeBatchEffect function from the limma R package,^114^ with time point included in the design matrix to preserve activation-associated expression differences. PCA was performed on batch-adjusted VST expression values to assess sample clustering by activation time point and experimental batch (Fig. S4B). Batch comparability was further evaluated by comparing mean VST expression values between the independently generated experiments at their shared 0 and 48 h time points, using Spearman correlation analysis (Fig. S4A). For the LI dataset, batch-adjusted VST values were averaged across biological replicates at each time point and standardized independently for each gene by calculating z-scores across the seven time-point means. Genes were ordered according to the time point of their largest absolute change in mean VST expression relative to 0 h, with the direction and magnitude of change used as secondary ordering criteria. No hierarchical clustering or predefined temporal groups were applied. Heatmap colors represent expression relative to each gene’s mean across the time course. Batch adjustment of VST expression values was performed exclusively for visualization (PCA and heatmaps) and did not affect the DESeq2 differential-expression analysis. For the αCIB dataset, the same standardization and gene-ordering procedures were applied to VST expression values without additional batch adjustment.

#### DNA repair factor concordance analysis

Concordance of DNA repair gene regulation between LI and αCIB stimulation was assessed by comparing gene-level log2FC values relative to resting B cells (0 h) for the 426 DNA Repair Universe genes measurable in both datasets (Fig. 4D). The LI reference dataset corresponded to the combined early and late RNA-seq experiments analyzed using DESeq2 with experimental batch included in the design (∼ group + batch), whereas the αCIB dataset was analyzed independently (∼ group). Gene-level comparisons were performed at 4, 8, 24, and 48 h, including additional 48 h comparisons involving the parallel LI internal control to assess experimental reproducibility and within-experiment concordance. Concordance of activation-induced changes between WT and *Aicda^−/−^* B cells was assessed at the transcript level at 48 h (Fig. 2B) and at the protein level at 48, 72, and 96 h (Fig. 2D). For all comparisons, Spearman’s rank correlation coefficients were calculated from paired log2FC values for jointly measurable DNA Repair Universe genes or individual protein entries, irrespective of statistical significance or fold-change magnitude.

#### Temporal classification of DNA repair gene regulation

Gene-level DESeq2 results from B cells stimulated with LI or αCIB were used to classify early-downregulated DNA Repair Universe genes into three mutually exclusive groups according to their later transcriptional regulation (Fig. 5, B and C). Median log2FC values were calculated across genes within each group at each time point. Genes significantly downregulated early in both stimulation conditions were identified by intersecting the corresponding gene sets, and their later classifications were compared to identify shared and differing transcriptional patterns. The heatmap of persistently downregulated genes was generated from the original DESeq2 log2FC values, using the nonlinear color transformation described in the figure legend.

#### Mouse DNA repair activation signature

A shared mouse DNA repair activation signature was defined using gene-level differential-expression results from the LI and αCIB activation time courses. Among the 426 DNA Repair Universe genes measurable in both datasets, genes were included if they met the differential-expression criteria defined above in the same direction (Up or Down) at one or more corresponding time points (4, 8, 24, 48, 72, or 96 h) under both stimulation conditions. This identified 217 genes. Sustained regulation across the activation time course was not required for signature membership.

#### In vivo scRNA-seq analysis of Hmces expression

Publicly available scRNA-seq data from *Grenov et al.* (2022,^99^; Broad Single Cell Portal SCP1813; Gene Expression Omnibus (GEO) GSE189819) were reanalyzed, restricting the quantitative analysis to the three control samples. The Naïve population comprised nonresponding antigen-specific B cells recovered from immunized mice. For the three-state analysis, the annotated Naïve and Pre-GC populations were retained, while EarlyGC_1 and EarlyGC_2 were combined to define the Early-GC population. Early memory B cells and plasmablasts were excluded from the analysis. Cell-level raw counts, normalized *Hmces* expression values, and sample and cluster annotations were downloaded from the Broad Single Cell Portal and imported into R. Raw counts were aggregated by mouse and cell state to generate pseudobulk profiles. Library-size normalization and differential-expression analysis were performed using edgeR^115^ with a quasi-likelihood generalized linear model accounting for mouse identity (design: ∼ mouse + state). *P* values were adjusted across all tested genes separately for each contrast using the Benjamini–Hochberg procedure. *Hmces* expression was quantified as pseudobulk log2 counts per million (log2CPM). The original portal-provided UMAP coordinates were matched to cell identifiers and used to visualize cell states and normalized *Hmces* expression.

#### Human RNA-seq analysis and mouse-human transcriptional conservation

Publicly available human B cell RNA-seq datasets from Aguiar et al. (2026,^101^; Zenodo record 15595470) and Guo et al. (2025,^100^; GEO accession GSE232769) were analyzed independently using their respective experimental conditions and reference populations (Fig. 7A). Mouse genes from the curated DNA Repair Universe were mapped to human orthologues using Ensembl Genes BioMart release 116, retaining only high-confidence one-to-one assignments (orthology type ortholog_one2one, confidence score = 1) with unique mouse and human Ensembl gene identifiers. Of the 426 measurable mouse DNA repair genes, 408 met these criteria, of which 405 and 377 had evaluable differential-expression results in the Aguiar and Guo datasets, respectively. Genes lacking eligible orthologue assignments or valid differential-expression statistics were excluded from the corresponding analyses.

Enrichment or depletion of transcriptionally regulated human DNA repair genes relative to the remaining evaluable transcriptome (Fig. 7B) was assessed using the same procedure described for the mouse datasets. Two-sided Fisher’s exact tests compared the proportions of significantly upregulated or downregulated genes (adjusted *P* value < 0.05 and log2FC ≥ 1 or ≤ −1, respectively) within the DNA Repair Universe and the remaining evaluable transcriptome. Each gene was counted once irrespective of multiple pathway memberships. Benjamini–Hochberg correction was applied across 10 comparisons (five dataset–time-point comparisons x two regulatory directions). The corresponding contingency-table counts and statistical results are provided in Table S10.

Pathway-level transcriptional regulation in human B cells was assessed at 24 h in the Aguiar and Guo datasets (Fig. 7C) using the same procedure described for the mouse datasets. Genes were matched to the 15 curated DNA Repair Universe categories through their one-to-one human orthologues, retaining multiple pathway memberships.

Mouse-human directional conservation of DNA repair transcriptional responses (Fig. 7D) was assessed using two complementary approaches. Overall conservation was evaluated for mouse DNA repair genes significantly regulated in the same direction following both LI and αCIB stimulation at each corresponding time point (4, 24, 48, and 72 h for the Aguiar dataset; 24 h for the Guo dataset). For each comparison, directional agreement was calculated as the proportion of evaluable orthologous genes showing the same direction of regulation in mouse and human, based on the sign of the human log2FC irrespective of statistical significance. Expected agreement and statistical significance were determined using 100,000 gene-label permutations, randomly sampling human Up and Down assignments without replacement from the evaluable human DNA Repair Universe while preserving the mouse Up/Down composition. One-sided empirical *P* values were calculated as (1 + number of permutations with agreement greater than or equal to the observed value)/(100,001). Benjamini–Hochberg correction was applied across the four Aguiar comparisons, whereas the single Guo comparison was evaluated using its unadjusted *P* value. Conservation of early transcriptional responses was assessed separately using mouse genes significantly upregulated (early-Up; 166 genes) or downregulated (early-Down; 106 genes) at 4 and/or 8 h following both LI and αCIB stimulation, allowing different early time points between conditions. For each human dataset and time point (Aguiar, 4 and 24 h; Guo, 24 h), directional agreement was calculated as the proportion of evaluable orthologous genes showing the corresponding positive or negative log2FC. Expected agreement was determined from the frequency of genes with the corresponding direction of regulation among all evaluable human DNA Repair Universe genes. Enrichment of directional agreement was assessed using one-sided hypergeometric tests, with Benjamini-Hochberg correction applied separately across the four Aguiar comparisons and the two Guo comparisons.

Gene-level mouse-human transcriptional responses were examined for the 130 DNA Repair Universe genes significantly downregulated at 4 and/or 8 h following mouse αCIB stimulation (Fig. 7E), including 106 also downregulated early following LI stimulation. Gene-level log2FC values were compared between mouse αCIB and the Aguiar dataset at 4 and 24 h, and between mouse αCIB and the Guo dataset at 24 h. Genes with valid log2FC values in both species at the corresponding time point were included, irrespective of statistical significance. Concordant negative responses were defined by negative log2FC values in both species. This analysis was descriptive, without additional statistical testing.

#### Proteomics data processing

Raw files were analysed with DIA-NN (version 1.8.1)^116^ in library-free mode against the mouse UniProt reference proteome including isoforms (UP000000589, March 2022) and a database of common contaminants, using a deep learning-predicted spectral library (trypsin, up to one missed cleavage, peptide length 7-30 amino acids, precursor charge 1-4, precursor m/z 300-1800, fragment m/z 200-1800, N-terminal methionine excision, carbamidomethylation of cysteine as fixed modification). Mass accuracies were optimised automatically on the first run, match-between-runs was enabled, and precursors were filtered at 1 % FDR. The DIA-NN main report was filtered for precursors with Q.Value, Protein.Q.Value and Lib.Q.Value of 0.01 or lower, and protein group quantities were taken as the MaxLFQ values calculated by DIA-NN for the passing precursors. Potential contaminants were removed and protein groups identified with at least two peptides were retained (8,739 of 10,308 protein groups).

#### Proteomics data statistical analysis

Data analysis was performed using R (version 4.3.2) using limma 3.56.2.^114^ MaxLFQ intensities were log2-transformed without further normalization. Protein groups with at least 9 valid values across the 24 runs were kept (8,145 protein groups); remaining missing values (5.3 % of all values) were imputed per run by random draws from a normal distribution shifted by 1.8 standard deviations below the run mean with a width of 0.3 standard deviations. Principal component analysis was performed on the centred, unscaled log2 data. Differential abundance between groups was tested with two-group moderated t-tests (limma, with intensity trend and robust empirical Bayes moderation), and p-values were adjusted per comparison by the Benjamini-Hochberg procedure; adjusted p < 0.05 was considered significant. Proteins with significantly increased or decreased abundance were defined by an adjusted *P* value ≤ 0.05 and log2FC ≥ 1 or ≤ −1, respectively. Enrichment or depletion of DNA repair proteins with increased or decreased abundance relative to the remaining evaluable proteome (Fig. 1G) was assessed using two-sided Fisher’s exact tests, as described for the transcriptomic datasets. DNA Repair Universe membership was established by matching mouse gene symbols, retaining individual protein entries without collapsing those corresponding to the same gene. Benjamini–Hochberg correction was applied across six comparisons for WT B cells (three time points x two regulatory directions). The corresponding contingency-table counts and statistical results are provided in Table S5. Proteomics data quality was assessed by PCA, data completeness before imputation, and examination of AID protein abundance using non-imputed MaxLFQ intensities (Fig. S3). AID was detected in all three wild-type samples at 48, 72 and 96 h and in none of the resting wild-type or *Aicda*^-/-^ samples; it was therefore treated as detected/not detected and not tested.

Linear regression analyses were performed using the stats package in R (version 4.1.1). For transcriptome-proteome comparisons, all 380 jointly measurable DNA Repair Universe genes were included irrespective of statistical significance or fold-change magnitude. For genes represented by multiple protein entries, protein log2FC values were averaged, and the lowest adjusted *P* value was retained for descriptive classification of differential regulation. Protein log2FC values were regressed on transcript log2FC values. For comparisons between WT and *Aicda^−/−^* proteomes, *Aicda^−/−^* protein log2FC values were regressed on WT protein log2FC values. Pearson’s and Spearman’s correlation coefficients were calculated for transcriptome–proteome comparisons at 48, 72, and 96 h (Fig. 1H and Table S5).

#### Statistical analysis of experimental data

Statistical analyses were performed using GraphPad Prism (version 10.6.1). Comparisons between two independent groups were performed using two-sided Mann–Whitney U tests, unless otherwise indicated. Data are presented as mean ± SD, unless otherwise indicated. The numbers of biological replicates and independent experiments, and statistical significance are indicated in the corresponding figure legends.

## Data availability

RNA-seq and mass spectrometry proteomics data generated in this study will be deposited in the NCBI Gene Expression Omnibus (GEO) and the ProteomeXchange Consortium *via* the PRIDE partner repository, respectively. Processed data and the curated DNA Repair Universe are provided in the supplementary tables.

## Acknowledgments

We thank all members of the Di Virgilio laboratory for discussions, particularly E. Kabrani for critical reading of the manuscript; N. Scharek for genotyping; and V. Vinayak Ashok for initial bioinformatics support. We thank the Proteomics (O. Popp and P. Mertins) and Flow Cytometry Technology Platforms of the Max Delbrück Center for their technical support; R. Altwasser for the initial exploratory RNA-seq analysis of the 48 h LPS-only dataset; R. Pavri (King’s College London, UK), M. Donsbach and S. Larionova (LMU Munich, Germany) for valuable discussions and feedback. We acknowledge the contributions of the many researchers whose work has advanced our understanding of DNA repair mechanisms and informed the construction of the DNA Repair Universe. M. Berruezo-Llacuna gratefully acknowledges the unwavering support of her late stepfather, P. J. Bosch de Basea Bordas.

Schematics in Fig. 1A, Fig. 3A, Fig. 4A, Fig. 6G, Fig. 7A, Fig. 8, Fig. S2D, and Fig. S6A were created using BioRender.com. This work was funded by the Initiative and Networking Fund of the President of the Helmholtz Association through the First-time Professorial Appointments of Excellent Women Scientists (W2/W3) program (to M.D.V.), the Deutsche Forschungsgemeinschaft (DFG, German Research Foundation) under Germany’s Excellence Strategy – EXC 3118 – project number 533770413 (Cluster of Excellence ImmunoPreCept to M.D.V. and D.B.), and the MDC-Weizmann Helmholtz International Research School for Imaging and Data Science from the NAno to the MESo (iNAMES) (to A.G.A.).

## Author contributions

M.B.L., A.G.A. and M.D.V. conceived the study; M.B.L. and A.G.A. designed and performed the majority of the experiments and contributed to data analysis, discussion and interpretation; C.P.P. and S.E. contributed to the CRISPRa experiments in primary B cells; M.B.L. and M.D.V. analyzed, interpreted and visualized the sequencing and proteomics data; A.I. processed the sequencing data and contributed to the analysis; J.S. and A.R.C. contributed to scientific discussions and the development of experimental strategies; M.D.V. and D.B. acquired funding for the study; M.B.L., A.G.A. and M.D.V. prepared the manuscript figures and tables; M.D.V. supervised all aspects of the study and wrote the manuscript; M.B.L. and A.G.A. reviewed and edited the manuscript.

---

**Figure S1.**
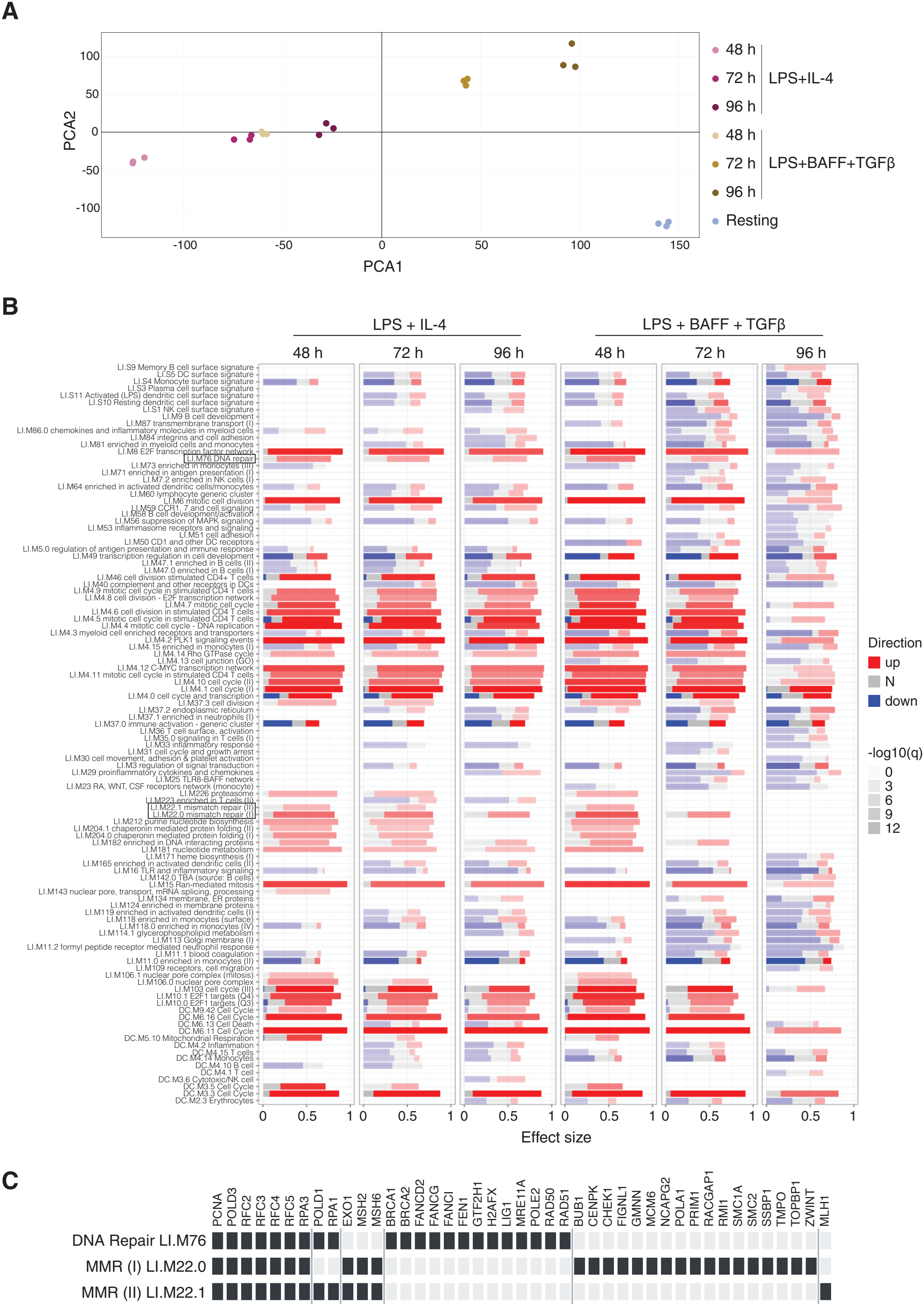
Global transcriptional remodeling and functional enrichment under LPS-based B cell activation conditions. A) PCA of the RNA-seq data obtained in the experiment outlined in Figure 1A. B) Functional enrichment analysis of biological modules using tmod.^112^ The input gene list was pre-filtered to include only genes with a log2FC ≥ 1 or ≤ −1 and an adjusted *P* value ≤ 0.05. Modules were retained for visualization based on an area under the curve (AUC) ≥ 0.65 and an adjusted *P* value ≤ 0.05. The direction of gene expression changes within each module is indicated by color coding (red, fraction of significantly upregulated genes; blue, fraction of significantly downregulated genes in that set). Statistical significance of enrichment is represented as −log10(q), where q denotes the multiple-testing-adjusted *P* value. DNA repair-related transcriptional modules are highlighted. C) Gene membership and overlap among the three predefined DNA repair-associated transcriptional modules: DNA repair (LI.M76), mismatch repair I (LI.M22.0), and mismatch repair II (LI.M22.1). The matrix illustrates the distribution of genes across the three modules, highlighting shared and module-specific memberships.

**Figure S2.**
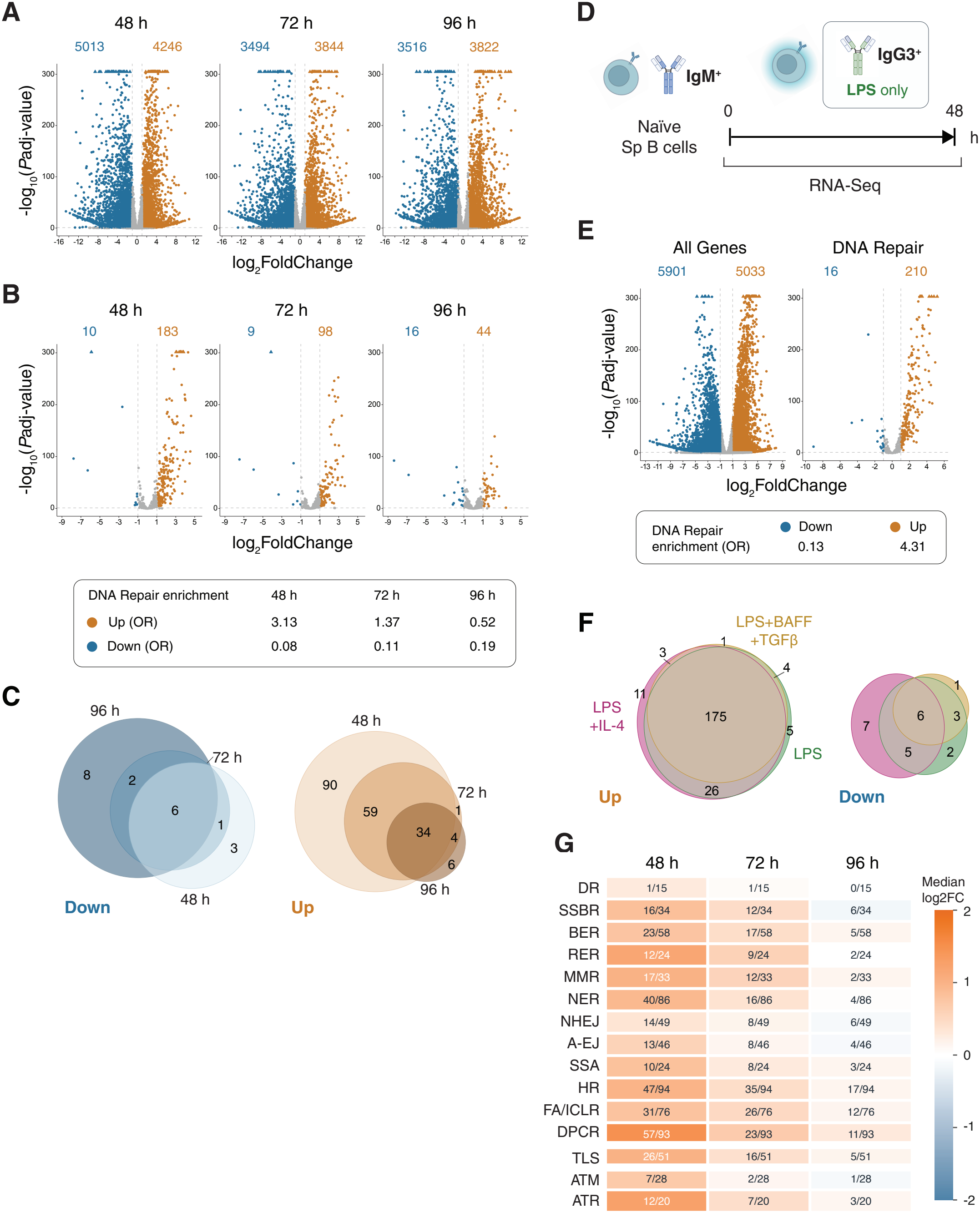
DNA repair gene upregulation is conserved across distinct LPS-mediated B cell activation conditions. A) Volcano plots showing whole transcriptome differential gene expression at 48, 72, and 96 h following LPS, BAFF, and TGFβ stimulation relative to resting B cells (0 h). Differential expression criteria and graphical conventions are as described in Fig. 1B. Experiment performed with 3 biological replicates. B) Differential expression of DNA Repair Universe genes under the same conditions as in panel A. Top: Volcano plots showing the transcriptional changes of genes belonging to the DNA Repair Universe. Differential expression criteria and graphical conventions are as in panel A. Bottom: Enrichment or depletion of upregulated and downregulated DNA repair genes relative to the remaining evaluable transcriptome, expressed as odds ratios (ORs), as described for Fig. 1D. For upregulation, the 95% confidence intervals were 2.56-3.82, 1.08-1.73, and 0.37-0.72 (adjusted *P* = 1.48 x 10^-27^, 0.00884, and 1.85 x 10^-5^); for downregulation, 0.04-0.14, 0.05-0.21, and 0.11-0.32 (adjusted *P* = 5.72 x 10^-35^, 1.00 x 10^-21^, and 2.73 x 10^-16^), respectively. C) Venn diagrams showing the temporal overlap of significantly upregulated and downregulated DNA repair genes, defined as in Fig. 1B. D) Schematic representation of LPS-only stimulation of primary mouse splenic B cells, with RNA-seq analysis performed at 48 h relative to resting B cells (0 h). E) Differential expression following LPS-only stimulation at 48 h relative to resting B cells. Top: Volcano plots showing transcriptional changes across the whole transcriptome and within the DNA Repair Universe. Differential expression criteria and graphical conventions are as described in Fig. 1B. Experiment performed with 3 biological replicates. Bottom: Enrichment or depletion of upregulated and downregulated DNA repair genes relative to the remaining evaluable transcriptome, expressed as odds ratios (ORs). The 95% confidence intervals were 3.53-5.25 for upregulation and 0.08-0.22 for downregulation (adjusted *P* = 6.68 x 10^-46^ and 3.23 x 10^-27^, respectively). F) Overlap of significantly upregulated and downregulated DNA Repair Universe genes at 48 h following LPS and IL-4, LPS, BAFF, and TGFβ, or LPS-only stimulation, relative to resting B cells, using the differential expression criteria described in Fig. 1B. Area-weighted diagrams show the shared and condition-specific gene populations, with intersection values indicating the number of genes. G) Transcriptional regulation of the 15 DNA Repair Universe categories following LPS, BAFF and TGFβ stimulation at 48, 72, and 96 h relative to resting B cells. Heatmap colors and numerical annotations are defined as in Fig. 1F.

**Figure S3.**
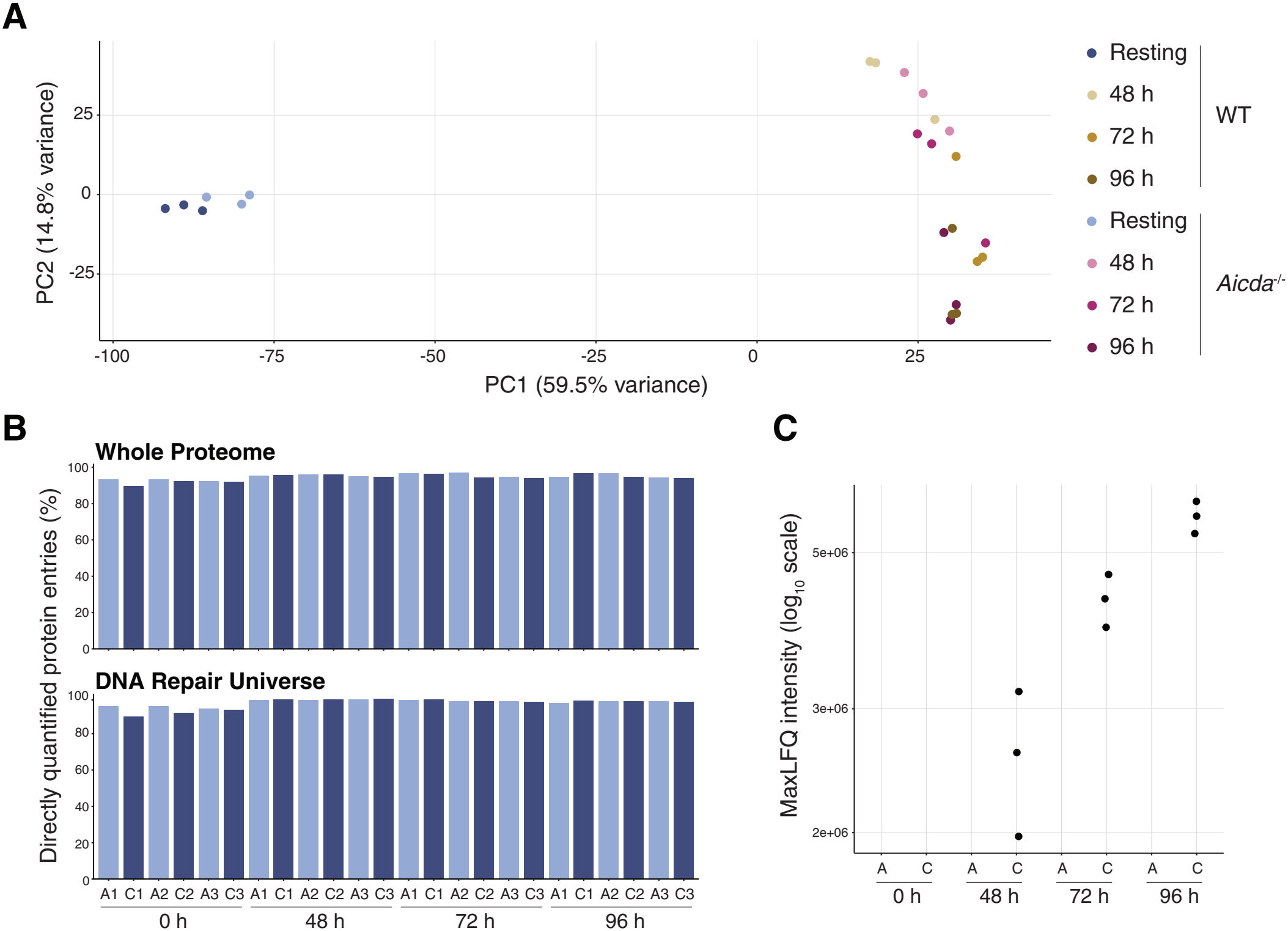
Quality control of the WT and *Aicda^−/−^* quantitative proteomics datasets. A) Principal component analysis (PCA) of the 24 proteomic samples from resting and LI-stimulated WT and *Aicda^−/−^* B cells at 0, 48, 72, and 96 h (n = 3 biological replicates per genotype and time point). B) Data completeness before imputation, expressed as the percentage of directly quantified protein entries per sample within the final filtered dataset, shown separately for the global proteome (top) and the DNA Repair Universe (bottom). A = *Aicda^−/−^* B cell sample (1 to 3 replicates); C = control (WT, 1 to 3 replicates). C) AID protein abundance across genotypes and time points, based on the original, non-imputed MaxLFQ intensities. Each point represents one biological replicate. Samples in which AID was not detected are represented by the absence of data points.

**Figure S4.**
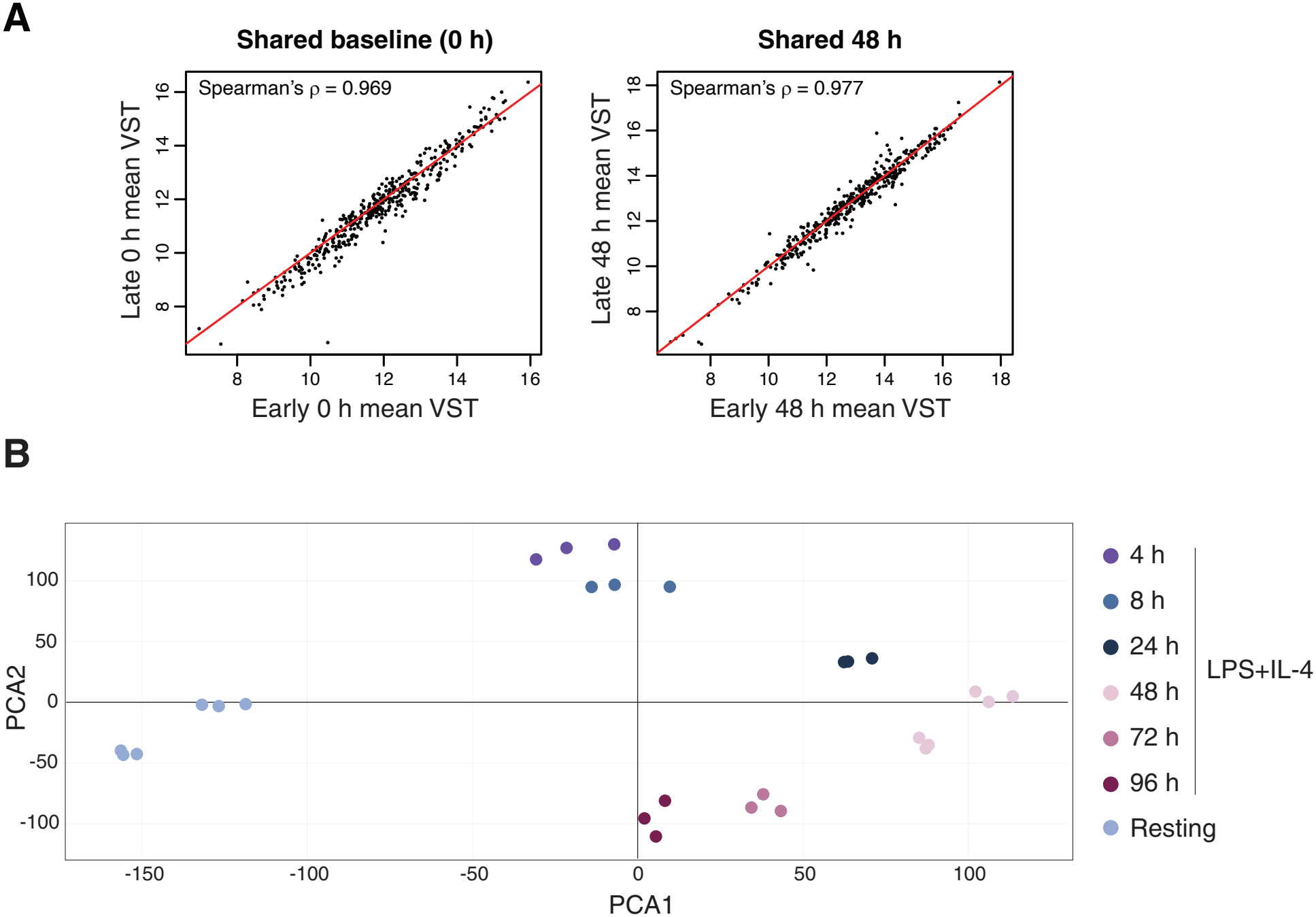
RNA-seq quality control and batch comparability across the early and late LPS and IL-4 activation time courses. A) Comparison of gene expression between the independently generated early and late RNA-seq experiments at their shared 0 h (left) and 48 h (right) time points. Scatterplots show mean unadjusted VST expression values for 426 measurable DNA Repair Universe genes, with each point representing one gene. Spearman correlation coefficients (ρ) are indicated in each plot. B) PCA of the combined early and late RNA-seq datasets after batch adjustment.

**Figure S5.**
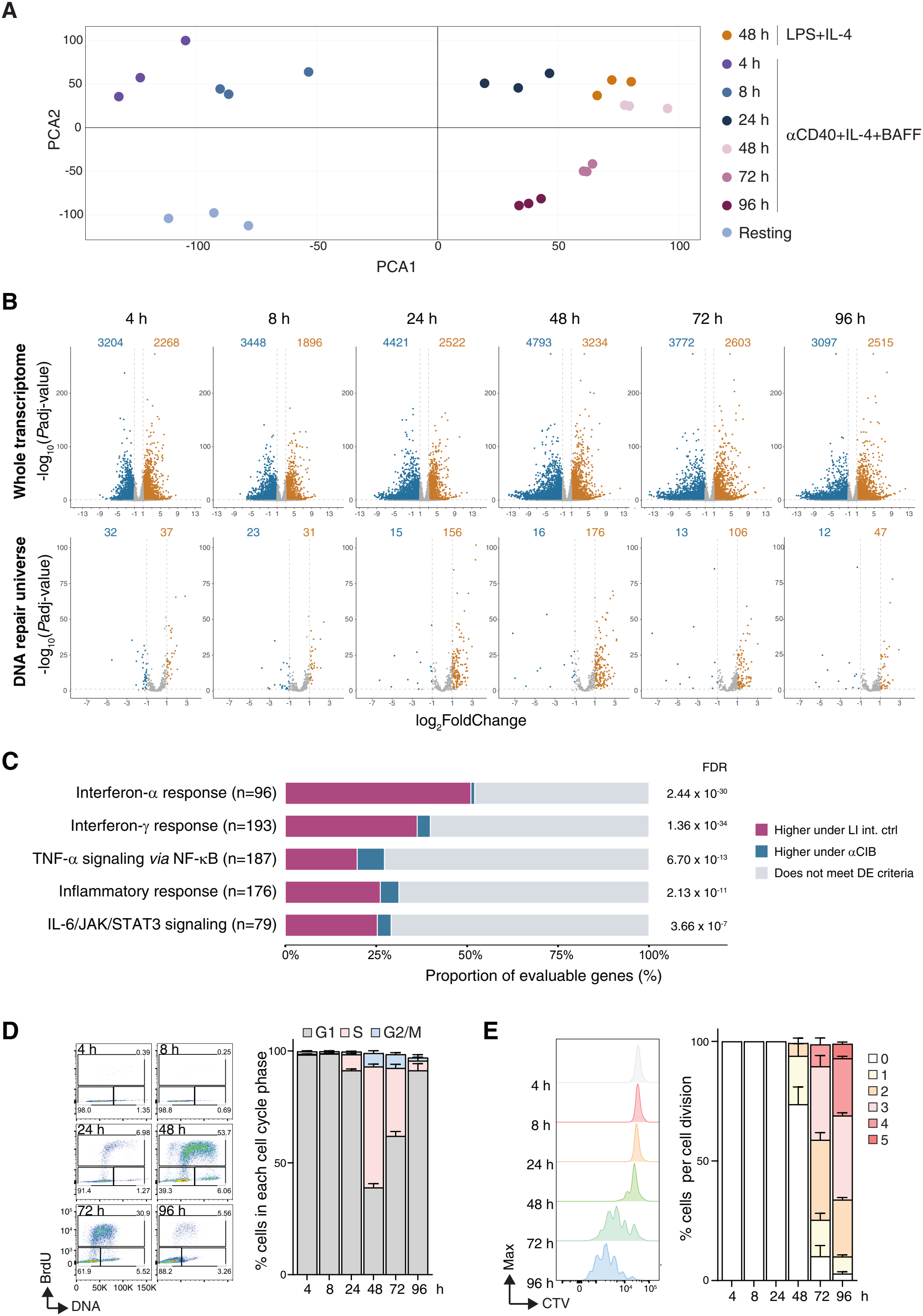
Transcriptional and functional characterization of CD40-mediated B cell activation. A) PCA of RNA-seq data from primary mouse splenic B cells stimulated with anti-CD40, IL-4, and BAFF (αCIB) at 0, 4, 8, 24, 48, 72, and 96 h, including the parallel LPS and IL-4 internal control (LI int. ctrl) at 48 h. Samples are distinguished by stimulation condition and activation time point. B) Differential gene expression following αCIB stimulation at 4, 8, 24, 48, 72, and 96 h relative to resting B cells (0 h). Volcano plots show transcriptional changes across the whole transcriptome (top) and within the DNA Repair Universe (bottom). Differential expression criteria and graphical conventions are as described in Fig. 1B. C) Differential regulation of selected MSigDB Hallmark transcriptional signatures in the direct comparison between LI int. ctrl and αCIB stimulation at 48 h. Five representative Hallmark gene sets were selected based on statistical significance, biological relevance, and limited gene-set redundancy. Stacked bars indicate the proportions of evaluable genes significantly more highly expressed under either stimulation condition or not meeting the differential-expression criteria (adjusted *P* value < 0.05 and |log2FC| ≥ 1). Numbers in parentheses indicate the total number of evaluable genes in each gene set. FDR values correspond to the original tmod functional-module enrichment analysis based on absolute log2FC ranking. D) Cell cycle distribution following αCIB stimulation, assessed by BrdU incorporation and DNA content analysis. Left: Representative flow-cytometry profiles. Right: Quantification of the proportions of cells in G1, S, and G2/M phases across two independent experiments (n = 4 biological replicates). E) Cell division kinetics during αCIB stimulation, assessed by CellTrace Violet dilution. Left: Representative flow-cytometry profiles showing successive cell divisions. Right: Quantification of the proportions of cells in each division generation across two independent experiments (n = 4 biological replicates). Data in panels D and E are presented as mean ± SD, with only the upper SD error bars displayed for clarity. The cell cycle and proliferation analyses were performed in parallel with the corresponding LI stimulation experiments presented in Fig. 3D and E, respectively.

**Figure S6.**
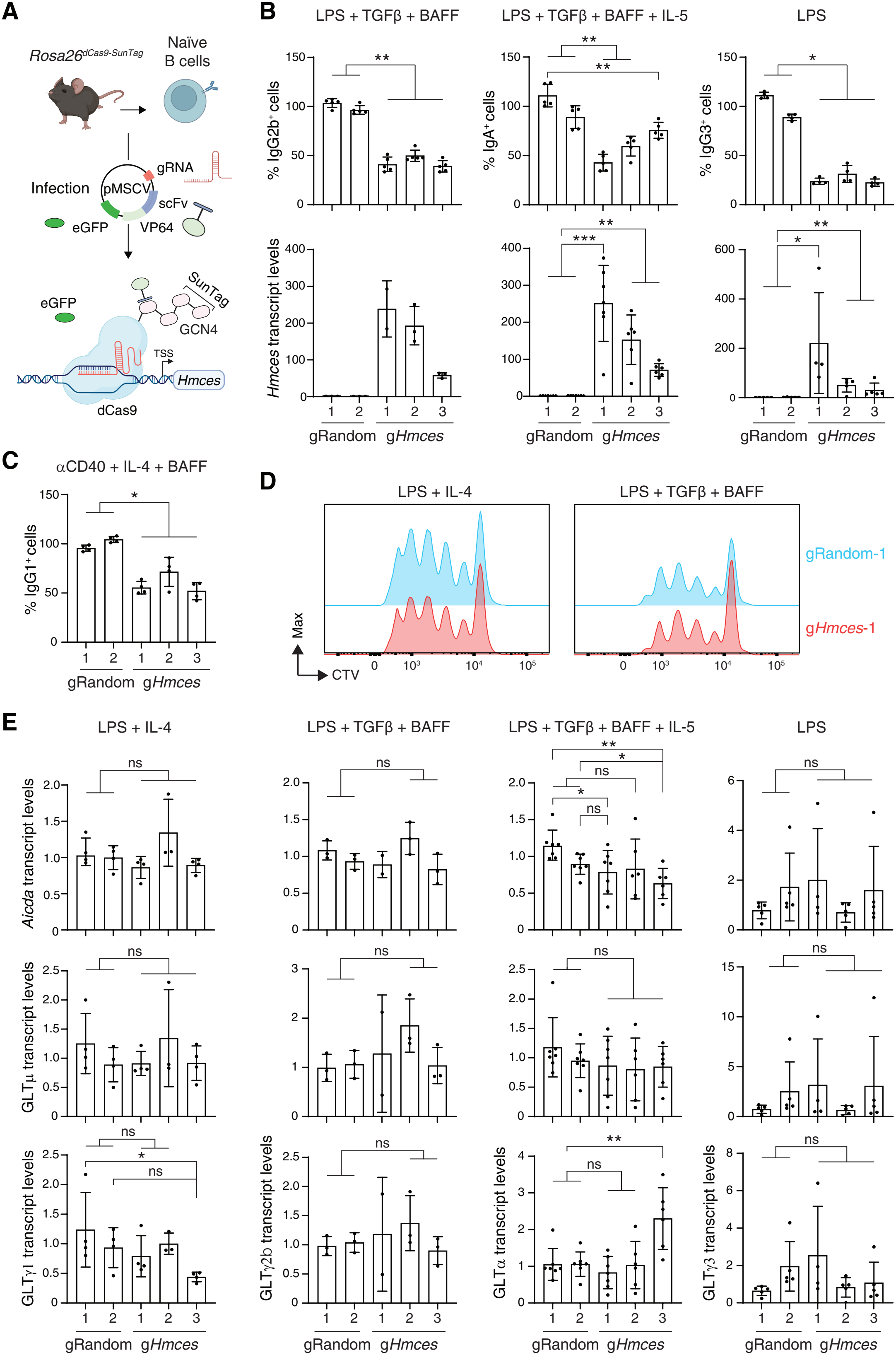
CRISPRa-mediated HMCES overexpression impairs CSR without detectable defects in B cell proliferation, *Aicda* expression, or germline transcription. A) Schematic representation of the CRISPR-mediated transcriptional activation (CRISPRa) strategy in primary mouse B cells. Splenic B cells from *Rosa26^dCas^*^9^*^-SunTag^* mice were transduced with pMSCV-based retroviral constructs co-expressing eGFP, a single-chain variable fragment fused to the VP64 transcriptional activation domain (scFv-VP64), and one of three guide RNAs targeting *Hmces* transcription start site (TSS) (g*Hmces*-1, −2, and −3) or two non-targeting controls (gRandom-1 and −2). The dCas9-SunTag system recruits multiple scFv-VP64 activators through repeated GCN4 peptide epitopes to promote transcriptional activation of *Hmces*. Schematic adapted from Kabrani *et al.* (2025).^48^ B) Top: Quantification of IgG2b^+^, IgA^+^, and IgG3^+^ cells among eGFP^+^-gated B cells at 96 h following stimulation with the corresponding isotype-specific cocktails (LPS, TGFβ, and BAFF; LPS, TGFβ, BAFF, and IL-5; or LPS alone, respectively). Values were normalized to the mean of the two corresponding gRandom controls within each biological replicate, which was set to 100%. Each point represents one biological replicate (n ≥ 4 biological replicates per isotype, across two independent experiments per isotype). Bottom: RT-qPCR analysis of *Hmces* expression in eGFP^+^-sorted B cells following 24 h of anti-CD180 treatment, viral transduction, and subsequent stimulation with the corresponding isotype-specific cytokine cocktails for 42 h. Expression values were normalized to *Ubc* and expressed relative to the average of gRandom-1 and gRandom-2, which was set to 1. Each point represents one biological replicate (n ≥ 2 per gRNA and stimulation condition, across at least two independent experiments per condition). C) Quantification of IgG1^+^ cells among eGFP^+^-gated B cells at 96 h following anti-CD40, IL-4, and BAFF stimulation. Values were normalized as described in panel B (top). Each point represents one biological replicate (n = 4 per gRNA across two independent experiments). D) Representative flow cytometry profiles showing B cell proliferation assessed by CellTrace Violet (CTV) dilution in eGFP^+^-gated B cells expressing gRandom-1 or g*Hmces*-1 at 72 h following LI (left) or LPS, TGFβ, and BAFF (right) stimulation. Data are representative of two biological replicates (one mouse each) for each stimulation condition. E) RT-qPCR analysis of *Aicda* (top) and germline transcripts (GLTμ, middle; GLTγ1, GLTγ2b, GLTγ3, and GLTα, bottom) in eGFP^+^-sorted B cells following 24 h of anti-CD180 treatment and an additional 42 h stimulation with the corresponding isotype-specific cytokine cocktails. Expression values were normalized as described in panel B (bottom). Each point represents one biological replicate (n ≥ 2 per gRNA and stimulation condition, across at least two independent experiments per condition). Statistical significance in panels B, C, and E was assessed using two-sided Mann-Whitney U tests comparing gRandom and g*Hmces* samples. Only comparisons against the gRandom controls are shown. In panel B, statistical annotations are restricted to significant differences. Data are presented as mean ± SD. ns: not significant; *: P < 0.05; **: P < 0.01; ***: P < 0.001.

**Table S1. Genome-wide differential gene expression at 48, 72, and 96 h following LPS and IL-4 stimulation.**

**Table S2. Genome-wide differential gene expression at 48, 72, and 96 h following LPS, BAFF, and TGFβ stimulation.**

**Table S3. Curated DNA Repair Universe and functional annotation.**

**Table S4. Genome-wide differential gene expression at 48 h following LPS-only stimulation and overlap of DNA repair gene regulation across LPS-based stimulation conditions at 48 h.**

**Table S5. Differential protein abundance following activation of WT and *Aicda^−/−^* B cells at 48, 72, and 96 h.**

**Table S6. Genome-wide differential gene expression and DNA repair gene enrichment following activation of WT and *Aicda^−/−^* B cells at 48 h.**

**Table S7. Genome-wide differential gene expression following LPS and IL-4 stimulation: original early (4-48 h) and combined batch-adjusted (4-96 h) RNA-seq analyses.**

**Table S8. Genome-wide differential gene expression at 4, 8, 24, 48, 72, and 96 h following anti-CD40, IL-4, and BAFF stimulation, including comparisons with the parallel LPS and IL-4 internal control at 48 h.**

**Table S9. Pathway-level transcriptional responses and concordant regulation of DNA repair factors during B cell activation.**

**Table S10. Pathway- and gene-level conservation of DNA repair transcriptional responses between mouse and human B cells.**

